# Emergent plant-microbiome interactions impact plant health at elevated temperature

**DOI:** 10.64898/2026.12.09.772589

**Authors:** Hannah M. McMillan, Nan Wu, Li Wang, Joshua Gilmer, Riley J. Reeves, Sheng Yang He

## Abstract

Elevated temperature impacts plant performance and microbial function. However, we have little understanding of how temperature impacts the interaction between plants and microbiota or how changes in these interactions influence plant health. Here, we show that changes in three-way plant-microbiota-environment interactions at elevated temperature significantly increase plant cuticle permeability and plant rosette biomass. We reveal one bacterial mechanism for these emergent properties, showing that some microbiota members produce novel cutinase enzymes that directly break down the outermost plant barrier. This activity causes hypersusceptibility to surfactant application and elicits wounding-related immune responses in plants, which could establish a signaling feedback loop to impact microbiota function. Our findings highlight the role of microbiota in the appearance of emergent three-way interaction phenotypes and plant performance at elevated temperature, revealing new targets to improve plant resilience in a warming climate.

## Introduction

Protection against abiotic and biotic stress begins with the outer barrier in all kingdoms of life. In prokaryotes, the outermost barrier is typically a cell wall or specialized membrane (Silhavy et al., 2010). In eukaryotes, the outermost cell layer is often designed to create a strong barrier (Elias and Friend, 1975). For prokaryotes and eukaryotes, substances such as polysaccharides, lipids, and waxes are often secreted and deposited on the cell surface to strengthen the barrier further. Many bacterial species, for example, produce extracellular matrix that contributes to biofilm formation and offers a variety of protections against antagonistic bacterial species as well as antibiotics, UV damage, and other abiotic stressors (Flemming et al., 2016, Gunn et al., 2016, Pratt and Kolter, 1999). Human epidermal cells deposit oils and waxes on the skin surface to support barrier function (Vietri Rudan and Watt, 2022, Vanderwolf et al., 2023). In plants, epidermal cells in the leaf use cutin and wax to create a strong, hydrophobic barrier called the cuticle (Yeats and Rose, 2013, von Wettstein-Knowles, 2016, González-Valenzuela et al., 2023).

Cuticle function in plants has been studied for decades, revealing key aspects of its role in plant survival and adaptation under a variety of environmental stresses (Arya et al., 2021, González-Valenzuela et al., 2023, Yeats and Rose, 2013, Domínguez et al., 2017, Liu et al., 2022b). For example, in response to drought or low humidity, plants may thicken the cuticle to prevent water loss via transpiration and subsequent desiccation (Kosma et al., 2009). The shiny cuticle surface also reflects heat, buffering the internal temperature of leaves and fruits and reducing evaporation (Li et al., 2019, Jian et al., 2022, Wang et al., 2025a, Johnson et al., 1983, Febrero et al., 1998, Martin and Rose, 2014). In response to elevated temperature, plants may increase or decrease cuticle thickness or alter cuticle composition to control water homeostasis (Liu et al., 2022b, Shepherd and Wynne Griffiths, 2006, Castorina et al., 2020, Domínguez et al., 2011b). While thicker cuticles may limit water loss, transpiration occurs more readily through a thinner cuticle, which can reduce leaf temperature through evaporative cooling (Monda et al., 2021, Garen and Michaletz, 2025, Slot et al., 2021, Li et al., 2025b, Schuster et al., 2016).

To fully understand how and why plants alter leaf cuticles at elevated temperature, it is important to consider the cuticle in the context of other leaf epidermal features. The leaf surface is composed of a variety of specialized cell types and features including stomata, guard cells, pavement cells, and trichomes (Martin and Glover, 2007, Glover, 2000, Ebert et al., 2010). In response to high temperature alone, plants open stomata to facilitate leaf cooling (Driesen et al., 2020, Pankasem et al., 2024, Urban et al., 2017, Zailaa et al., 2025). However, elevated temperature rarely occurs in nature without drought. In response to drought alone or combined elevated temperature and drought, plants close stomata to limit water loss and preserve leaf homeostasis (Driesen et al., 2020, Garen and Michaletz, 2025, Grossiord et al., 2020, Pirasteh-Anosheh et al., 2016, Huber et al., 2019). Because stomatal closure also reduces gas exchange, plants may reduce cuticle thickness or change cuticle composition such that gas exchange is able to continue through this barrier under adverse abiotic conditions (Garen and Michaletz, 2025, Schuster et al., 2016, Monda et al., 2021). Interestingly, the leaf epidermis and specifically the cuticle also limits leaf expansion (González-Valenzuela et al., 2023, Domínguez et al., 2011a, Javelle et al., 2011). As a result, a thinner cuticle could allow leaves to expand more, creating larger leaves with more surface area for evaporative cooling.

While these changes to the cuticle barrier may improve plant resilience to elevated temperatures, they also provide an altered surface environment for biotic interactions. The leaf surface provides a complex environment with a variety of niches for microbial inhabitants (Vorholt, 2012, Lindow Steven and Brandl Maria, 2003, Koskella, 2020, Remus-Emsermann and Schlechter, 2018, Thomas et al., 2024). In general, the leaf surface is a very harsh environment for microbes, and abiotic factors play major roles in shaping phyllosphere microbial communities (Mahmoudi et al., 2024, Cheng et al., 2019, Omae and Tsuda, 2022, Aydogan et al., 2018). Leaf surfaces are exposed to a wide variety of abiotic stress such as UV and elevated temperature, there is little water available for microbes, and nutrients may be extremely limited (Koskella, 2020, Leveau, 2019, Lindow Steven and Brandl Maria, 2003, Remus-Emsermann and Schlechter, 2018, Vorholt, 2012, Fitzpatrick et al., 2020, Müller et al., 2016). From one perspective, this allows plants to precisely control their microbiota by providing specific nutrients under specific environmental conditions (Yang et al., 2025, Shakir et al., 2021, Mechan-Llontop et al., 2023, Leveau and Lindow, 2001, Ryffel et al., 2016, Tang et al., 2023). Alternatively, plants may evolve different leaf surface architecture to provide niches for beneficial microbiome communities (Li et al., 2018, Capparotto et al., 2026, Doan et al., 2020, Yadav et al., 2005, Yan et al., 2022, Hunter et al., 2010). These evolutionary and mechanistic differences are partially revealed by the finding that even closely related plant genotypes have different microbiome communities (Bodenhausen et al., 2014, Rochefort et al., 2019, Bergelson et al., 2021, Wagner et al., 2016, Etemadi et al., 2017).

With respect to leaf cuticles specifically, altered cuticle composition is known to impact phyllosphere microbial communities and plant-microbe interactions (Aragón et al., 2017, Schreiber et al., 2004). For example, *Arabidopsis thaliana eceriferum* mutants have distinct leaf and stem wax composition compared to wild-type (Jenks et al., 1995) and also harbor unique bacterial communities (Reisberg et al., 2013). Maize *glossy* mutants with altered wax biosynthesis pathways display a similar phenotype where wax composition differentially affects abundance of unrelated bacterial species (Marcell and Beattie, 2002). Differences in wax composition on the abaxial versus adaxial leaf surface in peas impact fungal spore germination and appressoria formation (Gniwotta et al., 2005). It is also interesting to note that cuticular wax composition differs in young versus mature leaves (Zhu et al., 2018). Although not yet examined in detail, these differences in surface structure and composition could contribute to observed differences in microbial colonization across leaf and plant age (Zheng et al., 2025, Custódio et al., 2025, Wagner et al., 2016).

Changes in cuticle composition also have significant, if contradictory, impacts on plant-pathogen interactions. For example, reduced cutin content in tomato fruit cuticles caused by *cd1, cd2,* and *cd3* mutations increases susceptibility to *Botrytis cinerea* (Isaacson et al., 2009). Similarly, *gpat4, gpat8,* and *att1/cyp86a2* mutations in *Arabidopsis thaliana* reduce leaf cuticle cutin content and increase *Alternaria brassicicola* and *Pseudomonas syringae* susceptibility (Li et al., 2007, Xiao et al., 2004). Conversely, reduced cutin content in *Arabidopsis thaliana* leaves caused by *bre1/lacs2* and *bdg* mutations increases cuticle permeability and increases susceptibility to *Pseudomonas syringae,* but confers resistance to *Botrytis cinerea* and *Sclerotinia sclerotiorum* (Bessire et al., 2007, Chassot et al., 2007, Tang et al., 2007). Changes in wax composition also alter cuticle permeability and susceptibility to bacterial and fungal pathogens, though in the case of *eceriferum1* mutations increased permeability did not increase susceptibility to *Pseudomonas syringae* and did not confer resistance against *Sclerotinia sclerotiorum* (Bourdenx et al., 2011).

Inconsistencies between studies linking cuticle composition and properties to pathogen infection could be caused partially by complicating effects of microbiota. Indeed, of the studies above, those that found decreased cutin content increased pathogen susceptibility grew plants in non-sterile conditions, while all but one study with the opposite finding grew plants in pasteurized soil. Additionally, given that each of the mutants examined have different specific effects on cuticle composition, it is likely that microbiota composition or function varies between studies and could impact downstream pathogen resistance or susceptibility either directly or indirectly via the plant immune system (Vogel et al., 2016, Vogel et al., 2021, Chaudhry et al., 2021, Teixeira et al., 2019, Ritpitakphong et al., 2016, Schlechter et al., 2019, Hacquard et al., 2017, Vannier et al., 2019). This hypothesis has not yet been examined in detail; however, some evidence does indirectly support this possibility. For example, the *Arabidopsis thaliana min7* mutant has a thinner cuticle, reduced cutin content, and increased susceptibility to *Pseudomonas syringae* spray application, but not infiltration (Zhao et al., 2020). From a plant immunity perspective, AtMIN7 controls vesicle trafficking and apoplast water-soaking and is a known target for the *Pseudomonas syringae* effector protein HopM1 (Nomura et al., 2006). Microbiome composition of *min7* mutants is only slightly changed compared to wild-type Col-0; however, mutating CAD1, a downstream component of the broader MIN7 immune network, significantly increases endophytic microbiome load and decreases microbial alpha diversity (Chen et al., 2020). Together, this suggests a link between cuticle composition, leaf microbial communities, plant immune activation, and ultimately pathogen susceptibility.

To understand why and how plants recruit different microbial communities, most studies have explored colonization from a microbial perspective, examining the level of microbial growth, composition, and functional traits required for successful colonization and persistence in the phyllosphere. Indeed, substantial evidence suggests that microbial communities modify or exploit leaf surfaces to establish and survive. For example, *Erwinia herbicola* produces auxin, which could increase saccharide abundance on the leaf surface (Fry, 1989) and has been shown to improve *E. herbicola* fitness on the leaf surface (Brandl and Lindow, 1998). *Pseudomonas fluorescens* and other commensal bacteria increase leaf surface wetting and permeability through the production of surfactants or by altering the surface pH (Knoll and Schreiber, 2000, Schreiber et al., 2005). Decreased cuticle barrier function leads to increased water and possibly nutrient availability on the leaf surface, establishing an improved environment for bacterial survival (Schreiber et al., 2005, Derridj, 1996). Similarly, phyllosphere fungi and bacteria can produce cutinases to break down or break through the cuticle barrier (Fett et al., 1992, Ziv et al., 2018, Aragón et al., 2017, Purdy and Kolattukudy, 1975, Ueda et al., 2021). This enzymatic degradation releases cutin monomers that some microbes can use as a carbon source (Ueda et al., 2021, Li et al., 2002). Damaging the cuticle barrier either by surfactant production or enzymatically could also increase nutrient solubility or leaching from inside plant cells to the plant surface; though frequently hypothesized, this has yet to be confirmed (Ossola and Farmer, 2024).

Beyond specific interactions with plant leaf surfaces, microbiota composition is also influenced by environmental factors. For example, *in vitro* studies show that increasing temperature by 7°C or 14°C changes relative abundance of individual members within simple biofilm communities (Burman and Bengtsson-Palme, 2021). In bulk soil, elevated temperature can lead to decreased alpha diversity and increased beta diversity, with optimal alpha diversity improving community resilience to changing temperature (Rocca et al., 2019). In the presence of a plant, a long-term warming experiment in a natural grassland environment revealed that temperature increases as low as 2°C induce significant shifts in *Galium album* microbial community composition (Aydogan et al., 2018). Microbial composition and likely functional changes in response to elevated temperature could impact plant leaf surfaces and also have implications for plant health and resilience at elevated temperature, as microbiota play important roles in establishing normal plant immune responses (Paasch et al., 2023) and altered microbiome structure can induce disease-like symptoms in otherwise healthy plants (Chen et al., 2020, Pfeilmeier et al., 2024).

Simultaneously, abiotic factors like elevated temperature impact plant responses to microbes. For example, production of salicylic acid, a major plant defense hormone against biotic pathogens, is significantly reduced at elevated temperature (Li et al., 2025a, Huot et al., 2017, Li et al., 2020, Larkindale and Knight, 2002, Chan, 2022, Rossi et al., 2023). Decreased salicylic acid contributes to increased disease from *Pseudomonas syringae* (Huot et al., 2017). Elevated temperature also dampens the effector-triggered immune response occurring when the plant responds to pathogen effector proteins injected directly into the plant cell (Cheng et al., 2019, Zhu et al., 2010, Cheng et al., 2013). In addition to impacts on plant-pathogen interactions, altered plant immune responses shift microbiota composition (Chen et al., 2020, Cheng et al., 2024), creating a circular feedback loop where environment, plant genotype, microbiota, and pathogen status determine the final plant health outcome.

These previous findings illustrate a deep knowledge of two-way interactions between plants and the environment, plants and pathogens, and plants and microbiome communities. However, these interactions do not occur in isolation. Indeed, recent studies have begun to highlight how interactions between plant genotypes and environmental factors influence microbiota composition (Morella et al., 2020, Roux et al., 2023) and how plant genotype-selected microbial communities impact cold acclimation (Etemadi et al., 2017). These studies take the first step to characterize at a high level how interaction effects change three-way interaction outcomes, but we still do not have a deep understanding of how functional changes in the microbiota impact plant responses to elevated temperature, which plant and microbial mechanisms drive three-way interactions, or how altered higher-order interactions influence plant health.

Here, we show that examining three-way interactions between plants, microbiota, and environmental conditions reveals emergent properties of these systems that could be leveraged to improve plant health at elevated temperature. Specifically, we show that plant cuticle integrity is compromised at elevated temperature only in the context of microbiota colonization. Our data suggest that some members of the bacterial microbiome may change their function at elevated temperature to degrade the cuticle barrier. In combination with already thinner plant cuticles at elevated temperature, altered bacterial activity significantly increases cuticle permeability making plants hypersusceptible to surfactant application. At the same time, microbial colonization increases plant biomass at elevated temperature, potentially through the combination of plant– and microbe-mediated leaf surface remodeling mechanisms. To understand the delicate balance between leaf surface remodeling and microbial function at elevated temperature, we provide evidence for one bacterial mechanism of leaf surface modification in the context of plant responses to combined colonization and temperature conditions. Further understanding of this mechanism and mechanisms of other emergent properties in plant-microbiome-environment contexts unveils new targets for agricultural treatments to improve plant resilience and plant health in a changing climate.

## Results

### Microbiota colonization compromises plant leaf cuticle and cell wall integrity at elevated temperature, leading to increased surfactant sensitivity

To evaluate how three-way interactions between plants, the environment, and microbiota impact plant performance at elevated temperature, we explored whether any new phenotypes emerged in plants grown at elevated temperature with microbiota colonization compared to plants grown at elevated temperature or with colonization alone. Indeed, we identified several emergent properties in the combined condition impacting aboveground and belowground plant tissue. For example, in *A. thaliana* ecotype Col-0, rosette biomass increased substantially in the combined condition compared to elevated temperature or colonization alone, resulting in a significant temperature x microbiome interaction effect (Figure 1A). Lateral root length increased similarly, though the interaction was not significant (Supp. Figures 1A-1B).

**Figure 1.**
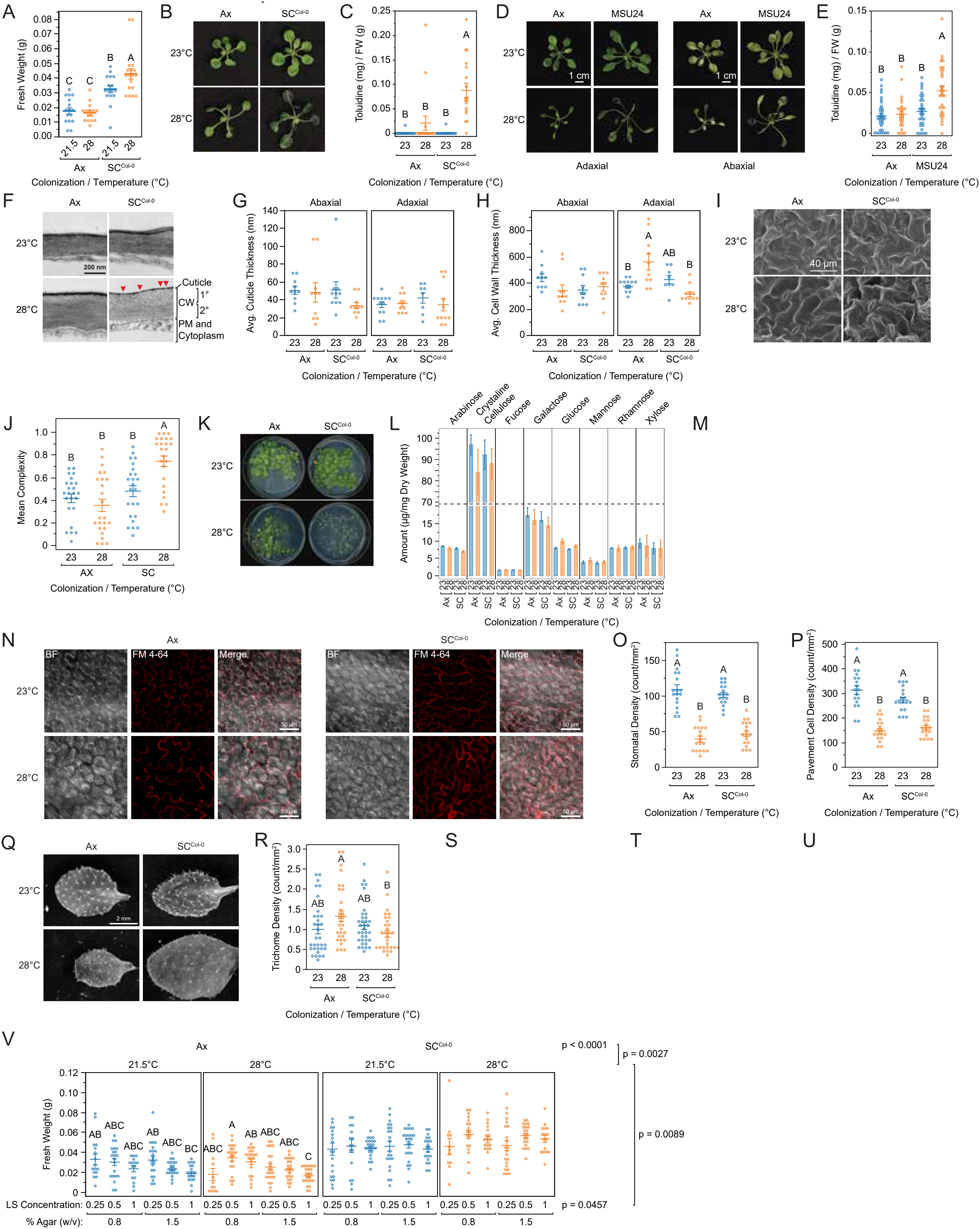
Microbiota colonization compromises plant leaf cuticle and cell wall integrity at elevated temperature, leading to increased surfactant sensitivity. (A) Rosette fresh weight for *A. thaliana* Col-0 plants grown on agar plates for 3 weeks at 21.5°C or 28°C under axenic (Ax) or SynCom colonized (SynCom^Col-0^) conditions. Statistics: Two-way ANOVA, Tukey’s Honestly Significant Difference (HSD). Main effect of colonization at p < 0.0001; Interaction effect of colonization x temperature at p = 0.0336. (B) *A. thaliana* rosettes stained with 0.05% Toluidine Blue. Plants were grown on agar plates for 3 weeks at 23°C or 28°C under Ax or SynCom^Col-0^ colonized conditions. Representative images from n = 3 experimental replicates, each with 6 plants per treatment condition. (C) Quantification of Toluidine Blue staining in (B). Statistics: Two-way ANOVA, Tukey’s HSD. Main effect of colonization at p = 0.0015; Main effect of temperature at p < 0.0001; Interaction effect of colonization x temperature at p = 0.0016. (D) *A. thaliana* rosettes stained with 0.05% Toluidine Blue. Plants were grown in the soil-based gnotobag system for 3 weeks at 23°C or 28°C without colonization (Ax) or with colonization from a natural soil community (MSU24). Images show the adaxial and abaxial surfaces to aid staining visualization. Representative images from n = 3 experimental replicates, each with at least 6 plants per treatment condition. Scale bar = 1 cm. (E) Quantification of Toluidine Blue staining in (D). Statistics: Two-way ANOVA, Tukey’s HSD. Main effect of colonization at p < 0.0001; Main effect of temperature at p = 0.0008; Interaction effect of colonization x temperature at p = 0.0049. (F) TEM images of *A. thaliana* leaves grown on agar plates for 3 weeks in conditions as indicated. Red arrows highlight regions of the leaf cuticle with unusual morphology. CW: Primary (1°) and secondary (2°) cell wall; PM: Plasma membrane. Representative images from n = 3 experimental replicates, each with at least 6 plants per treatment condition. Scale bar = 200 nm. (G) Quantification of leaf cuticle thickness from TEM images of abaxial and adaxial leaf surfaces. Plants were grown on agar plates for 3 weeks in conditions as indicated. At least 30 measurements were taken from each image to obtain an average thickness. n = 3 experimental replicates, each with at least 6 plants per treatment condition. Statistics: Two-way ANOVA, Tukey’s Honestly Significant Difference (HSD). No significant differences were observed for cuticle thickness across conditions. (H) Quantification of cell wall thickness from TEM images of abaxial and adaxial leaf surfaces. Measurements reflect total thickness, including 1° and 2° cell walls. Plants were grown on agar plates for 3 weeks in conditions as indicated. At least 30 measurements were taken from each image to obtain an average thickness. n = 3 experimental replicates, each with at least 6 plants per treatment condition. Statistics: Two-way ANOVA, Tukey’s Honestly Significant Difference (HSD). Main effect of colonization at p = 0.0236. (I) SEM images of *A. thaliana* leaves grown on agar plates for 3 weeks in conditions as indicated. Images display adaxial leaf surfaces. Representative images from n = 3 experimental replicates, each with at least 6 plants per treatment condition. Scale bar = 40 µm. (J) Mean complexity score of *A. thaliana* leaves grown on agar plates for 3 weeks in conditions as indicated. Complexity is a composite score derived from grayscale values in SEM images of adaxial leaf surfaces. Statistics: Two-way ANOVA, Tukey’s Honestly Significant Difference (HSD). Main effect of colonization at p < 0.0001; Main effect of temperature at p = 0.0345; Interaction effect of colonization x temperature at p = 0.0009. (K) *A. thaliana* rosettes treated with 100µL/L Silwet L-77. Plants were grown on agar plates for 3 weeks in conditions as indicated. Representative images from n = 3 experimental replicates. (L) Leaf cell wall composition analysis for *A. thaliana* grown on agar plates for 3 weeks in conditions as indicated. Statistics were conducted individually for each component. Statistics: Two-way ANOVA, Tukey’s Honestly Significant Difference (HSD). Arabinose: Main effect of colonization at p = 0.017; Main effect of temperature at p = 0.0232. Glucose: Main effect of colonization at p = 0.0202; Main effect of temperature at p = 0.0007. No statistical significance was detected for other cell wall components. (M) (N) Confocal images of *A. thaliana* leaves grown on agar plates for 3 weeks in conditions as indicated and stained with FM4-64 to visualize epidermal cell boundaries. BF: Brightfield. Representative images from n = 3 experimental replicates, each with at least 6 plants per treatment condition. Scale bar = 50 µm. (O) Stomatal density quantification from confocal images of *A. thaliana* leaves grown on agar plates for 3 weeks in conditions as indicated and stained with FM4-64. Statistics: Two-way ANOVA, Tukey’s Honestly Significant Difference (HSD). Main effect of temperature at p < 0.0001. (P) Pavement cell density quantification from confocal images of *A. thaliana* leaves grown on agar plates for 3 weeks in conditions as indicated and stained with FM4-64. Statistics: Two-way ANOVA, Tukey’s Honestly Significant Difference (HSD). Main effect of temperature at p < 0.0001. Interaction effect of colonization x temperature at p = 0.0347. (Q) Transilluminated images of *A. thaliana* leaves grown on agar plates for 3 weeks in conditions as indicated to visualize trichomes. Representative images from n = 3 experimental replicates, each with at least 6 plants per treatment condition. Scale bar = 2 mm. (R) Trichome quantification from transilluminated leaf images. Plants were grown on agar plates for 3 weeks in conditions as indicated. Statistics: Two-way ANOVA, Tukey’s Honestly Significant Difference (HSD). Interaction effect of colonization x temperature at p = 0.0185. (S) (T) (U) (V) Rosette fresh weight for *A. thaliana* plants grown on agar plates for 3 weeks under varying nutrient (LS), agar, colonization, and temperature conditions. Statistics: Multi-factor ANOVA, Tukey’s Honestly Significant Difference (HSD). Whole Model: Main effect of colonization at p < 0.0001; Interaction effect of colonization x temperature at p = 0.0027; Main effect of nutrient concentration at p = 0.0457; Interaction effect of nutrient condition x temperature at p = 0.0089. Data was subdivided by colonization before Tukey HSD. Unless otherwise indicated, n = 3 experimental replicates, each with at least 6 plants per treatment condition. Scatter points display the values for individual plants. Horizontal lines and error bars indicate means ± SEs; p < 0.05 in all statistical tests. Conditions not connected by the same letter are statistically significantly different.

Most striking was the impact of combined treatment on leaf surface properties. Using a toluidine blue assay to assess cuticle integrity, we found that leaf cuticle permeability was significantly increased at elevated temperature only in the context of a synthetic bacterial community or a natural community in both plate– and soil-based growth conditions (Figures 1B-1E). Visualization with TEM confirmed that the leaf cuticle was thinner, contained substantially less epicuticular wax, and even appeared to have breaks in the cuticle layer (Figures 1F-1G). Additionally, TEM visualization showed altered cell wall structure in the combined condition, including decreased cell wall thickness and an apparent disorganization of the primary cell wall as indicated by a lack of parallel fibers (Figures 1F and 1H). Further visualization with SEM revealed large cracks in the cuticle and epidermis as well as altered topography only in the combined condition (Figure 1I-1J). Alongside these observations, we noted that plants grown at elevated temperature with microbiota colonization were hyper-susceptible to damage caused by the surfactant Silwet L-77 (Figure 1K, Supp. Figure 1C). Increased surfactant susceptibility is likely a direct result of compromised barrier function.

To determine if the altered permeability and morphology was caused by changes in the composition of cell walls or cuticle at elevated temperature with microbiota colonization, we measured the abundance of monomeric components of these structures. In the cell wall, no components showed a significant interaction effect between colonization and temperature (Figure 1L, Supp. Figure XXX). However, arabinose and glucose both had significant, though opposite, main effects of temperature and colonization (Figure 1L). While arabinose decreased at elevated temperature, with colonization, and decreased further in the combined condition, glucose increased at elevated temperature (Figure 1L). Interestingly, glucose increased less at elevated temperature when plants were colonized (Figure 1L).

Altered cuticle and cell wall structure can lead to changes in patterning for other epidermal features, such as stomata and trichomes (Bird and Gray, 2003). To investigate whether other epidermal features were impacted under our combined condition, we imaged the leaf surface and mapped stomatal and trichome abundance, density, and patterning as well as epidermal pavement cell size. Overall, leaf area increased at elevated temperature with microbiota colonization (Supp. Figure 1D). Stomatal density and index decreased significantly at elevated temperature in colonized and axenic conditions (Figure 1N-O, Supp. Figure 1E). Stomatal baseline aperture and closure in response to the elicitor flg22 was unchanged in response to individual or combined conditions (Supp. Figure 1F). Pavement cell density decreased at standard temperature with colonization, decreased further at elevated temperature, and decreased in the combined elevated temperature and colonization condition (Figure 1P). Confocal images showed that decreased pavement cell was due to increased pavement cell expansion in individual and combined conditions (Figure 1N). However, the decrease in stomatal density was not caused entirely by an increase in pavement cell size, as stomatal index followed the same pattern as stomatal density (Supp. Figure 1E). Trichome density followed a different pattern, where density increased slightly with colonization or elevated temperature, but returned to baseline in the combined condition (Figure 1Q-R). SEM images confirmed pavement cell phenotypes and showed that stomatal size and morphology was unaltered under combined conditions (Figure 1S). Interestingly, the trichome bases were collapsed and trichome spikes were thinner and often twisted in the combined condition (Figure 1T), reminiscent of immature trichome phenotypes from characterized cuticle mutants (Wellesen et al., 2001).

Increased cuticle permeability was exacerbated under pleiotropic abiotic stressors. As nutrient, and therefore salt, concentration increased, toluidine blue staining also increased (Figure 1U). Similarly, increasing the agar concentration to simulate drought led to increased toluidine blue staining (Figure 1U). Combining elevated temperature, high nutrient content, and drought-like conditions resulted in the strongest toluidine blue staining (Figure 1U). This suggests that abiotic stresses contribute additively or synergistically to increased cuticle permeability under colonized conditions and may indicate that epidermal changes are a general plant response to three-way interactions.

Intriguingly, rosette biomass phenotypes are also exacerbated under pleiotropic abiotic stressors and negative impacts can be mitigated by microbiota colonization. For example, without microbes, increasing (1X) or decreasing (0.25X) the nutrient concentration under standard agar conditions (0.8%) resulted in decreased rosette biomass (Figure 1V). However, under mild drought stress (1.5% agar), rosette biomass was increased in all but the lowest nutrient concentration (Figure 1V). Elevated temperature (28°C) reduced biomass under mild drought conditions, but increased biomass under standard agar conditions in all but the lowest nutrient concentration (Figure 1V).

Microbiota colonization increased rosette biomass in all conditions and rescued the negative impacts of all abiotic stressors. With colonization, elevated temperature (28°C) no longer led to decreased biomass in any condition (Figure 1V). While biomass was still lower in the decreased nutrient concentration (0.25X), biomass in the increased nutrient concentration (1X) was equivalent to standard conditions when microbes were present (Figure 1V). Most striking was that colonization increased rosette biomass most under mild drought conditions (1.5% agar) and increased nutrient concentration (1X), completely reversing the phenotype observed in axenic conditions (Figure 1V). Collectively, these results show that three-way interactions drive major plant phenotypes and produce emergent properties when any of the three interaction components shift. We were curious to explore the molecular mechanisms behind these new interactions and determine if the same or different mechanisms controlled the various emergent properties.

### Colonization x temperature effect alters cuticle and wax biosynthesis gene expression and wounding response gene expression in Col-0

Changes to plant leaf cuticle including those that would increase permeability could facilitate increased leaf expansion and, therefore, increased overall rosette biomass. To investigate how plant responses to the combination of elevated temperature and microbiota colonization may increase cuticle permeability, we asked first whether expression changed for genes involved in cutin and wax biosynthesis, polymerization, and deposition. Toluidine staining occurred only in the combined condition, and cuticle thickness and wax abundance were reduced the most at elevated temperature with microbiota colonization (Figures 1B-1H). However, cuticle thickness and wax abundance were decreased to varying degrees at elevated temperature or with microbiota colonization alone (Figures 1F-1H). Therefore, if changes in plant gene expression were the main driver of altered cuticle permeability and epidermal phenotypes, we hypothesized that expression of positive genetic regulators would be reduced in individual conditions but reduced further under combined conditions. Alternatively, negative regulators of biosynthesis and deposition may be increased in individual conditions and increased further under combined conditions.

What we found instead was a wide variety of expression patterns across individual and combined conditions (Figures 2A-2L). Abundance of one transcript, *BODYGUARD 1* (*BDG1*), which encodes an α/β hydrolase fold protein, supported our hypothesis where expression was decreased at elevated temperature or with microbiota colonization and decreased further under combined conditions (Figure 2F). Elevated temperature or microbiota colonization alone generally decreased transcription of all selected cutin and wax marker genes (Figures 2A-2L). In the combined condition, expression was less predictable, but most transcripts still had decreased abundance compared to the axenic, standard temperature control (Figures 2A-2L). Abundance patterns were not always consistent within steps of the cutin and wax pathways. For example, *CYP86A8*, *GPAT6*, *GPAT4*, and *DCR*, all involved in cutin biosynthesis and polymerization, showed different abundance patterns across individual and combined conditions (Figures 2A-2D). Similarly, markers for cutin transport and deposition (Figures 2E-2F), wax biosynthesis and fatty acid elongation (Figures 2G-2J), and wax export (Figures 2K-2L) showed slightly different patterns across conditions. Inconsistent abundance patterns across conditions within stages of cutin and wax production suggested that these pathways may not be solely responsible for the observed changes in cuticle permeability.

**Figure 2.**
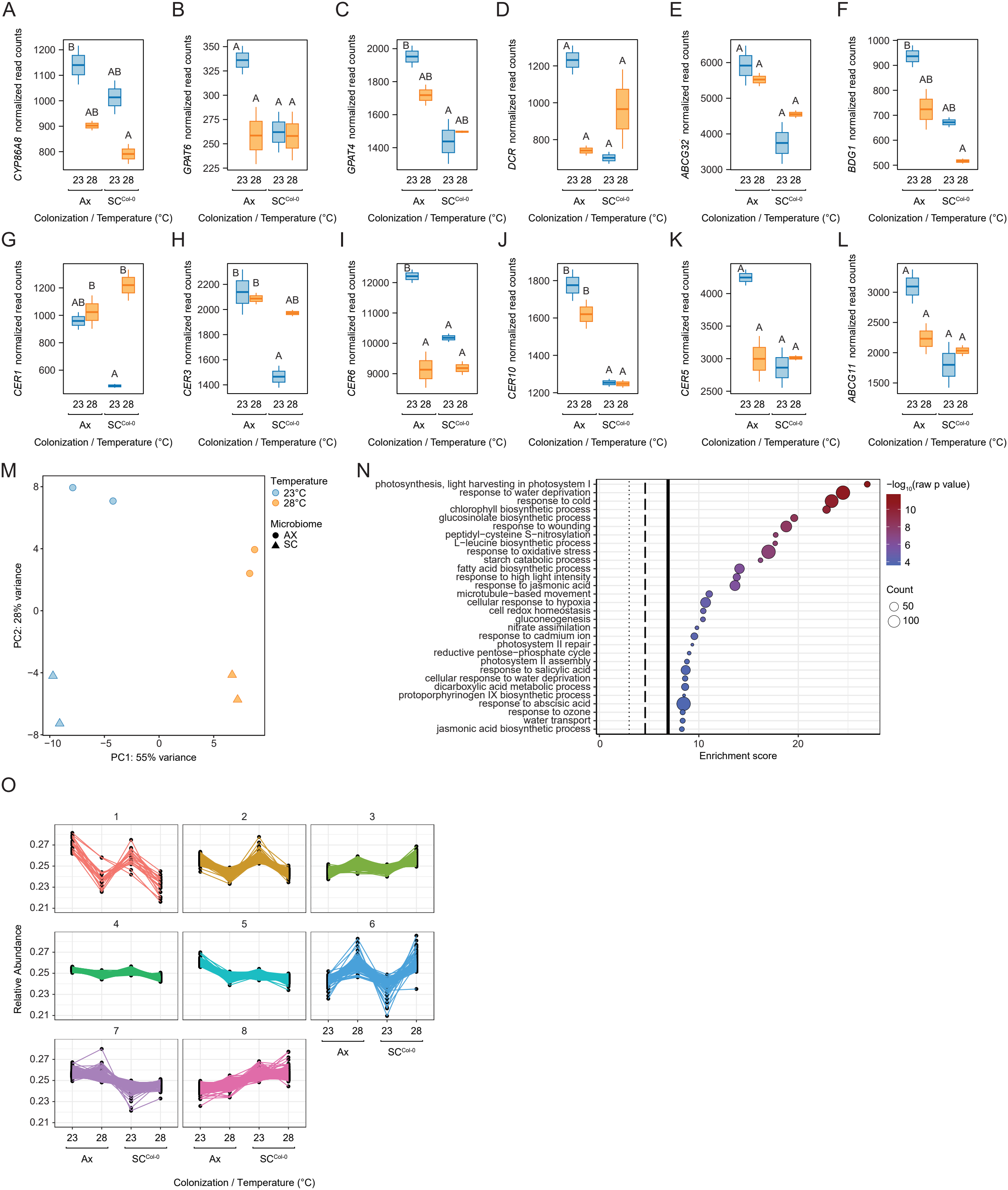
Combined colonization and temperature effect alters cuticle and wax biosynthesis gene expression and wounding response gene expression in *A. thaliana* Col-**0.** (A-L) Normalized read counts from RNAseq data for indicated genes. Plants were grown for 3 weeks on agar plates in conditions as indicated. Statistics: Multi-factor ANOVA, Tukey’s Honestly Significant Difference (HSD). (M) Principal components analysis for RNAseq data. Plants were grown for 3 weeks on agar plates in conditions as indicated. (N) Biological process gene ontology enrichment scores for genes with significant colonization x temperature interaction effects in the RNAseq dataset. Enrichment score is calculated using –log_10_(raw p-value). Only the top 30 GO terms are displayed. Vertical lines indicate significance thresholds: solid line indicates p = 0.001; long dashes indicate p = 0.01; short dashes indicated p = 0.05. (O) Relative abundance of genes from 8 K-means clusters. Clusters include only genes with significant colonization x temperature interaction effects. Transcript abundance is indicated for each plant growth condition tested in the RNAseq experiment. The RNAseq experiment included n=2 replicates for each plant growth condition. RNA was extracted individually for at least 6 rosettes and combined with samples of the same condition to form 2 experimental replicates. Box plots display median expression value with 25^th^ and 75^th^ percentiles. Whiskers indicate 1.5X the interquartile range. p < 0.05 in all statistical tests. Conditions not connected by the same letter are statistically significantly different.

To gain a broader understanding of how plant transcription changed in individual versus combined conditions, we used RNAseq to examine overall expression patterns. These data showed that elevated temperature accounts for 55% of the variation in transcript abundance, while microbiota colonization contributes 28% of the variation, collectively accounting for the majority of overall changes in transcription (Figure 2M). We then subdivided the data and performed GO enrichment analysis to determine if any abundance patterns could explain the cuticle permeability or rosette biomass phenotypes.

First using a targeted approach, we expanded our marker gene set to all genes in GO categories related to cutin or wax production. Indeed, we found that one transcript annotated with cutinase activity, *CDEF1*, showed decreased abundance at elevated temperature or with microbiota colonization and further decreased abundance in the combined condition (Supp. Figure 2A). Some transcripts involved in cutin biosynthesis processes, wax biosynthesis processes, cuticle development, and positive regulation of wax biosynthetic processes showed similar trends, which could match the increased permeability and toluidine staining observed in the combined condition (Supp. Figure 2A). However, within each GO category there were genes with differing patterns across conditions, supporting our conclusions from the initial, more limited analysis (Figures 2A-2L). Additionally, it is unclear how reduced expression of a cutinase gene may contribute to increased cuticle permeability.

Taking an unbiased approach to ask which genes were involved specifically in the plant response to the combined temperature and colonization condition, we filtered our RNAseq data set for transcripts that had a significant temperature x microbiota interaction effect. Intriguingly, these transcripts were enriched for GO biological process categories related to jasmonic acid signaling and wounding-related responses (Figure 2N), which are typically activated during plant responses to leaf surface, cuticle, and cell wall damage. To analyze this subset further, we used K means clustering and performed GO enrichment analysis on each cluster (Figure 2O). Cluster 5 and cluster 7 matched the pattern we predicted for positive regulators of cutin and wax processes, where abundance was lower in individual conditions and even lower in the combined condition (Figure 2O). These clusters were enriched for fatty acid biosynthetic processes, fatty acid oxidation, and pectin– and cell wall-related biological process categories as well as molecular functions including hydrolase activity, fatty acid elongase activity, fatty acid binding, long-chain fatty acid-CoA ligase activity, and many functions related to cell wall components (Supp. Figures 3A-3D). These data could suggest that plants downregulate genes involved in cuticle formation at elevated temperature, with microbiota colonization, and further under combined conditions, thus leading to increased cuticle permeability.

**Figure 3.**
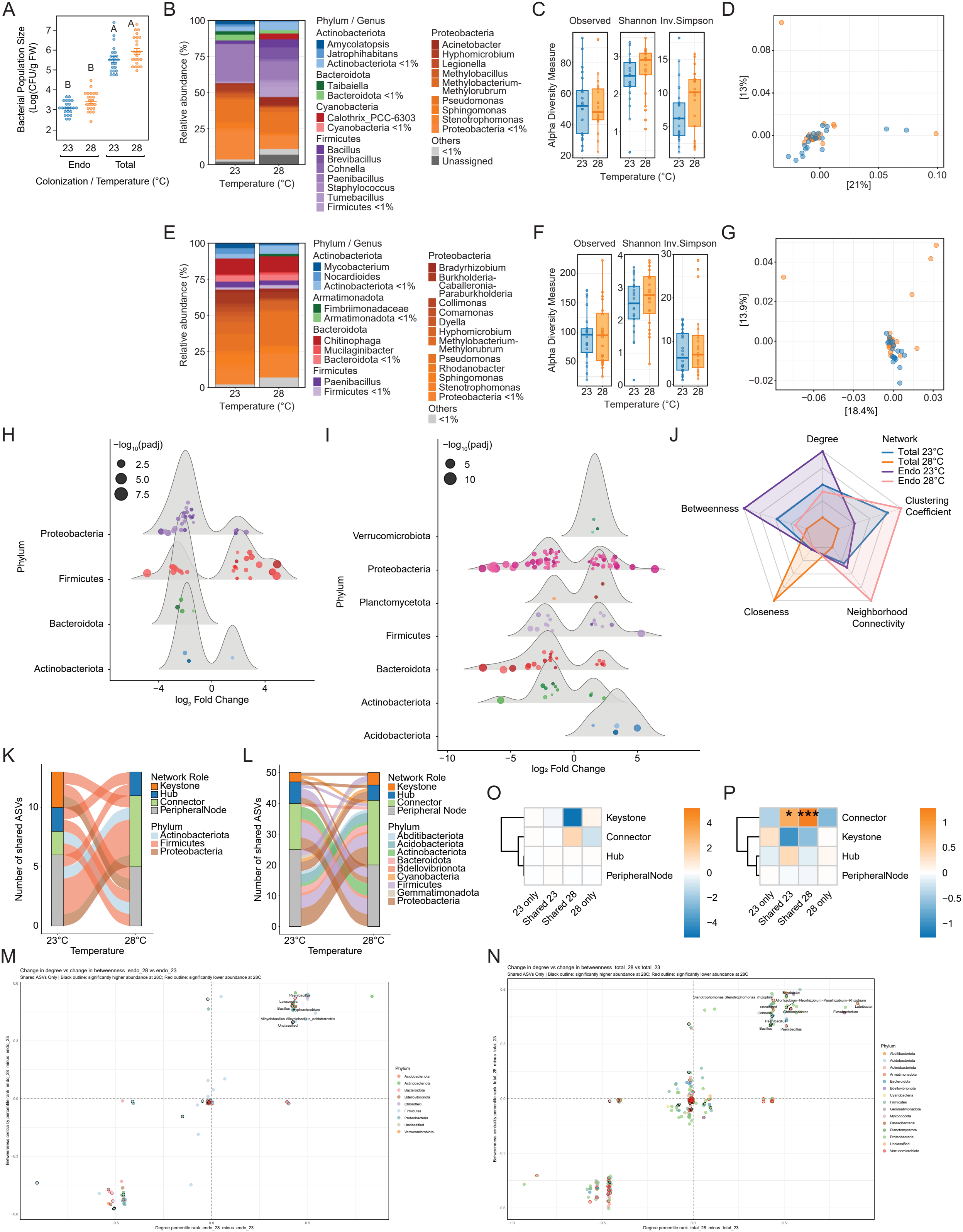
Microbiota load and composition are only slightly altered under elevated temperature conditions. (A) Bacterial endophytic and total population sizes in leaves from soil-grown *A. thaliana*. Plants were grown for 5 weeks at 23°C or 28°C. Statistics: Two-way ANOVA, Tukey’s Honestly Significant Difference (HSD). Main effect of leaf compartment at p < 0.0001; Main effect of temperature at p = 0.0022. (B-D) Endophytic bacterial community composition (B), alpha diversity (C), and beta diversity (D). In (B), colors represent relative abundance of different phyla with shading for different genera. (C) Box plots display median expression value with 25^th^ and 75^th^ percentiles. Whiskers indicate 1.5X the interquartile range. Statistics: Student’s T-test for each measure of alpha diversity. No significant differences were detected. (D) Weighted Unifrac shows no clear separation of samples by temperature. (E-G) Total bacterial community composition (E), alpha diversity (F), and beta diversity (G). In (E), colors represent relative abundance of different phyla with shading for different genera. (F) Box plots display median expression value with 25^th^ and 75^th^ percentiles. Whiskers indicate 1.5X the interquartile range. Statistics: Student’s T-test for each measure of alpha diversity. No significant differences were detected. (G) Weighted Unifrac shows no clear separation of samples by temperature. (H-I) Log_2_ fold-change at 28°C versus 23°C of ASVs from endophytic (H) and total (I) communities arranged by phylum. Points display individual ASVs; increasing point size indicates corresponding increase in significance. Ridgeline height is proportional to the number of ASVs. Plots include only significant ASVs. Phyla with fewer than two ASVs are excluded for clarity. (J) Overall network centrality metrics for total and endophytic communities at 23°C and 28°C. Networks were constructed independently for each condition. Metrics were scaled using percentile ranking to normalize values between 0 and 1, then compared across networks. (K-L) Changes in network roles between 23°C and 28°C for endophytic (K) and total (L) communities. Stacked bars indicate the proportion of nodes assigned to each network role at the indicated temperature. Ribbons indicate nodes that change roles between temperatures. Ribbon color indicates phylum. Ribbon thickness is proportional to the number of nodes. Peripheral to peripheral node transitions are excluded for clarity of visualization. (M-N) Change in degree versus change in betweenness centrality at 28°C versus 23°C for endophytic (M) and total (N) communities. Plots include only ASVs present in both the 23°C and 28°C networks. Black outlines indicate ASVs with significantly higher abundance at 28°C. Red outlines indicate ASVs with significantly lower abundance at 28°C. Colors indicate phylum. ASVs that increased in network importance at 28°C by degree and betweenness metrics and had significant differences in abundance are labeled. (O-P) Network role enrichment for endophytic (O) and total (P) communities. Columns represent ASVs present in only the 23°C network, only the 28°C network, or shared between both networks. Because network roles changed between temperatures, shared 23°C and shared 28°C columns include the same nodes with enrichment calculated for the network roles assigned at the respective temperature. Asterisks indicate statistical significance with * corresponding to p = 0.05 and *** corresponding to p = 0.001. All microbiota community metrics are calculated from n=3 experimental replicates with at least 8 plants per condition.

With respect to rosette biomass, we observed increased biomass with microbiota colonization and further increased biomass in the combined condition (Figure 1A). Therefore, we predicted that transcripts with a similar pattern may contribute to microbiota-dependent growth promotion, while transcripts with the opposite pattern may negatively regulate growth in a microbiota-dependent manner. Cluster 8 most closely resembled the patterns observed for increased biomass, and cluster 3 showed the highest abundance in the combined condition (Figure 2O). To our surprise, these clusters were enriched for biological processes related to salicylic acid, jasmonic acid, responses to both bacteria and fungi, defense responses, and wounding (Supp. Figures 3E-3H), similar to the overall enrichment results for transcripts with significant interaction between elevated temperature and microbiota colonization (Figure 2N). This result was unexpected because defense and wounding-related categories would be typically associated with growth restriction rather than growth promotion. Collectively, our RNAseq results suggest that changes in plant transcriptional programs may be in response to external forces altering leaf surfaces rather than direct regulators of leaf surface differences in the combined condition. Indeed, even increased rosette biomass could result from the leaf surface changes.

### Microbiota network changes under elevated temperature conditions point to key functional shifts

Plant gene expression suggested that in the combined condition, plants may downregulate genes involved in cuticle formation (Figures 2A-2L, 2O, and Supp. Figures 2A, 3A-3D). However, it is important to consider that our untargeted K-means clusters contain both positive and negative regulators of various cuticle-related processes. Indeed, decreased abundance of negative regulators in the combined condition is likely given that the one transcript annotated with cutinase activity follows this pattern (Supp. Figure 2A). If true for other negative regulators, this finding could suggest that plants change gene expression to counter an externally mediated increase in cuticle permeability.

We were especially intrigued by this possibility given that plants seem to be sensing and responding to leaf surface damage in the combined condition as indicated by wounding-related transcript enrichment (Figures 2N-2O, and Supp. Figures 3E-3H). Chewing insects and fungi break down plant cell walls, releasing damage-associated molecular patterns (DAMPS) that include monomeric cell wall components (Choi and Klessig, 2016, Tanaka and Heil, 2021, Bacete et al., 2018). Plants then sense DAMPS and initiate jasmonic acid and wounding-related plant defense responses, which include pathways to restore the outer barrier and directly inhibit the insect or fungus (Bacete et al., 2018, Choi and Klessig, 2016, Tanaka and Heil, 2021). Given this, we wondered if the bacterial microbiota may directly increase cuticle permeability using similar mechanisms to break down the outer leaf barrier.

To explore whether the bacterial microbiota could damage the cuticle barrier directly at elevated temperature in the context of a plant, we characterized bacterial load and community composition at elevated temperature (Figure 3). Previous studies show that endophytic bacterial communities play particularly important roles in plant health (Chen et al., 2020, Lata et al., 2018, Nian et al., 2023, Velásquez et al., 2022, Cheng et al., 2024, Paasch et al., 2023). Therefore, we characterized both total and endophytic communities in our conditions. Both endophytic and total bacterial load increased slightly at elevated temperature, resulting in a significant temperature effect (Figure 3A). Despite some compositional differences at the phylum and genus level at elevated temperature (Figure 3B), endophytic communities did not show significant differences in alpha diversity metrics across temperatures (Figure 3C), and samples did not cluster by temperature using beta diversity metrics (Figure 3D, and Supp. Figures 4A-4C). Similar to endophytic communities, genera abundance in total communities did not change dramatically at elevated temperature, alpha diversity was unchanged, and samples did not cluster by temperature using beta diversity metrics (Figures 3E-3G, and Supp. Figures 4D-4F).

**Figure 4.**
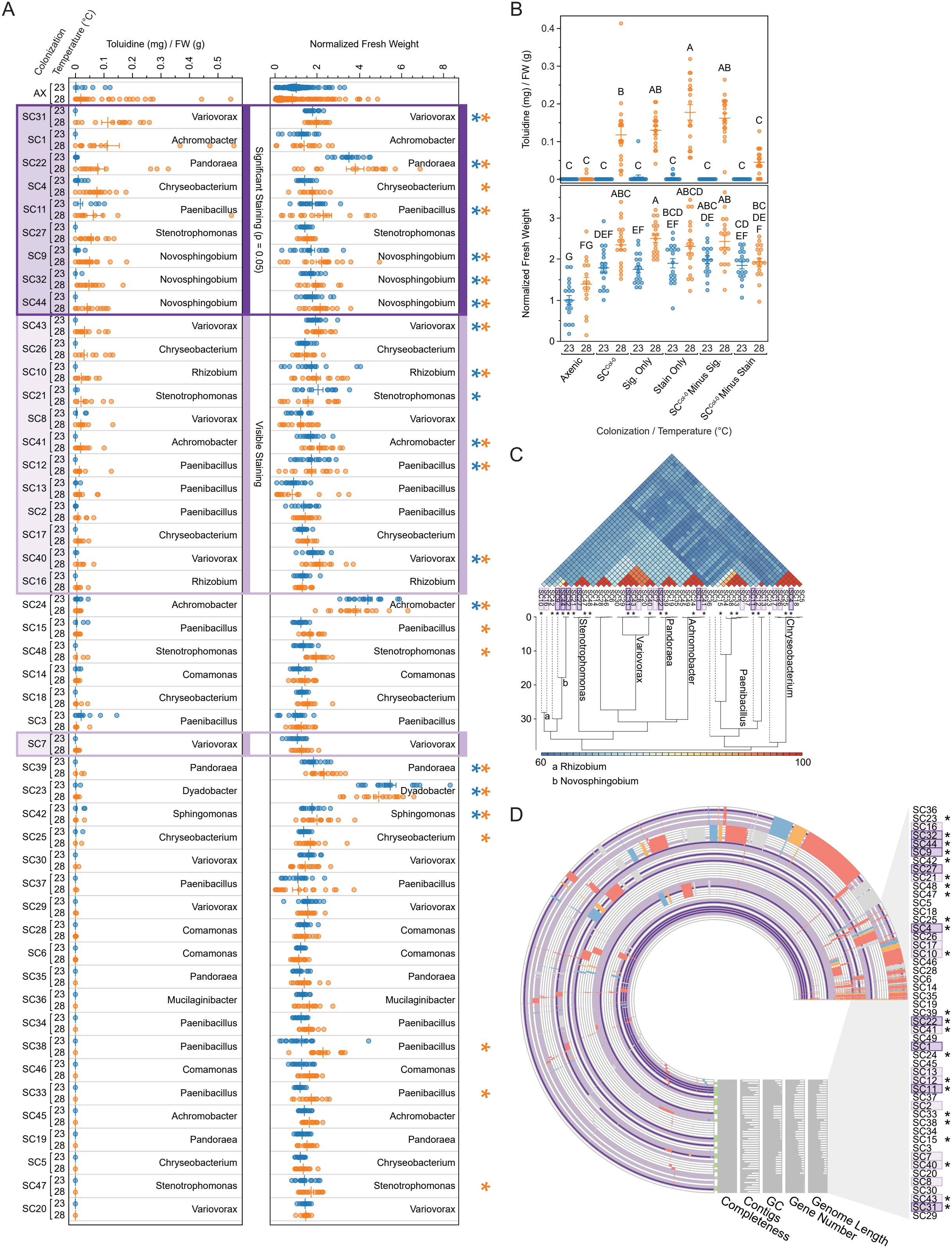
Synthetic community strains are able to compromise cuticle integrity and promote rosette biomass at elevated temperature. (A) Toluidine blue staining quantification (left) and normalized rosette fresh weight for *A. thaliana* plants grown on agar plates for 3 weeks at 23°C or 28°C and colonized as indicated with individual SynCom members. Rows are ordered from most staining at 28°C to least staining. Statistics: Two-way ANOVA, Tukey HSD. Dark purple shading and bar indicate significantly higher staining compared to uncolonized plants at 23°C. Lavender shading and bar indicate strains with visible staining at 28°C. Rosette fresh weight is normalized to the uncolonized 23°C control. Significant differences in fresh weight relative to the uncolonized control at 23°C are indicated by asterisks to the right. Blue asterisks (left) indicate significantly higher fresh weight for the colonized condition at 23°C. Orange asterisks (right) indicate significantly higher fresh weight for the colonized condition at 28°C. Labels indicate genera. (B) Toluidine blue staining quantification (top) and normalized rosette fresh weight at 23°C and 28°C for *A. thaliana* plants grown on plates for 3 weeks and colonized with varying SynCom subsets. Axenic: uncolonized. SC^Col-0^: complete synthetic community (SynCom). Sig. Only: only SynCom members with significantly higher staining than the uncolonized 23°C control. Stain Only: SynCom members with significant staining and those that produce visible staining. SC^Col-0^ Minus Sig.: complete SynCom excluding members with significant staining. SC^Col-0^ Minus Stain: complete SynCom excluding members with significant or visible staining. (C) Average nucleotide identity of SynCom genomes. Dark purple boxes indicate strains that induce significantly higher staining in colonized plants compared to uncolonized plants at 23°C. Lavender boxes indicate strains that induce visible staining at 28°C. Asterisks indicate strains that lead to significantly higher rosette fresh weight at 23°C or 28°C in colonized plants compared to the uncolonized 23°C control. Plot generated with IPGA v 1.09(Liu et al., 2022a). (D) Pangenome clusters of orthologous genes (COGs) across all SynCom members. Bar plots in lower middle display genome completeness, number of contigs, GC content, gene number, and genome length for each SynCom genome. Corresponding SynCom member annotations are displayed to the right. Dark purple boxes indicate strains that induce significantly higher staining in colonized plants compared to uncolonized plants at 23°C. Lavender boxes indicate strains that induce visible staining at 28°C. Asterisks indicate strains that lead to significantly higher rosette fresh weight at 23°C or 28°C in colonized plants compared to the uncolonized 23°C control. Colors on the circle plot indicate different COG types. Blue: Cellular processes and signaling. Orange: Information storage and processing. Red: Metabolism. Gray: Poorly characterized and unannotated. Original plot generated with IPGA v 1.09(Liu et al., 2022a) and modified with annotations for staining and fresh weight significance. In (A-B), n=3 experimental replicates with at least 6 plants per condition. Individual inoculations (A) were tested in batches with an uncolonized control included for each batch. Scatter points display the values for individual plants. Points from all batches are displayed for the uncolonized controls in individual inoculations, leading to a higher number of points for each uncolonized temperature condition (n=216) compared to each colonized temperature condition (n=18). Lines and error bars indicate means ± SEs; p < 0.05 in all statistical tests. Conditions not connected by the same letter are statistically significantly different.

Intriguingly, changes in the number or abundance of genera that make up less than one percent of the total community appear to drive overall compositional differences at the phylum level (Figure 3B). For example, Proteobacteria genera that make up less than one percent of the total may contribute substantially to the reduced percentage of Proteobacteria overall in endophytic communities at elevated temperature, as their relative abundance is reduced by nearly half at 28°C compared to 23°C despite the relative abundance of most other proteobacteria genera remaining constant (Figure 3B). Because these genera comprise a small proportion of the community, overall measures of alpha and beta diversity may not change dramatically or at all if abundance of these members changed at elevated temperature. However, if these low abundance members serve as keystone species performing important roles in community structure or functional output, even small changes in abundance could have dramatic impacts on community performance and interaction with plant hosts (Davic, 2003, Hale and Koprowski, 2018, Mills et al., 1993, Wang et al., 2025b).

Using differential abundance analysis, we identified 142 out of 2948 ASVs in the total community and 74 out of 1952 ASVs in the endophytic community whose abundance changed significantly at elevated temperature (Supp. Tables 1-2). Of these, in the total community 63 increased in abundance at elevated temperature and 78 decreased in abundance (Supp. Tables 1-2). In the endophytic community, 35 increased in abundance and 39 decreased in abundance at elevated temperature (Supp. Tables 1-2). Many taxa with significant changes in abundance were members of genera constituting less than one percent of the community for both endophytic and total populations (Supp. Figures 5A-5B, and Supp. Tables 1-2). Indeed, ASVs with low abundance were statistically more likely to have significant changes in abundance at elevated temperature (Supp. Figures 5C-5D). Notably, significant taxa changed differently in response to temperature at the phylum level. For example, in the endophytic community, Bacteroidota and Proteobacteria abundance tended to decrease at elevated temperature, while Firmicutes and Actinobacteriota taxa had a wide range of temperature responses (Figure 3H, and Supp. Figure 6A). In the total community, Bacteroidota and Actinobacteriota had the strongest negative responses to temperature (Figure 3I, and Supp. Figure 6B). Proteobacteria had a wider range of responses, though still showed a slightly higher frequency of decreased abundance (Figure 3I, and Supp. Figure 6B). Though there were few significant taxa in Acidobacteriota or Verrucomicrobiota, all members of these phyla increased in abundance at elevated temperature (Figure 3I, and Supp. Figure 6B).

**Figure 5.**
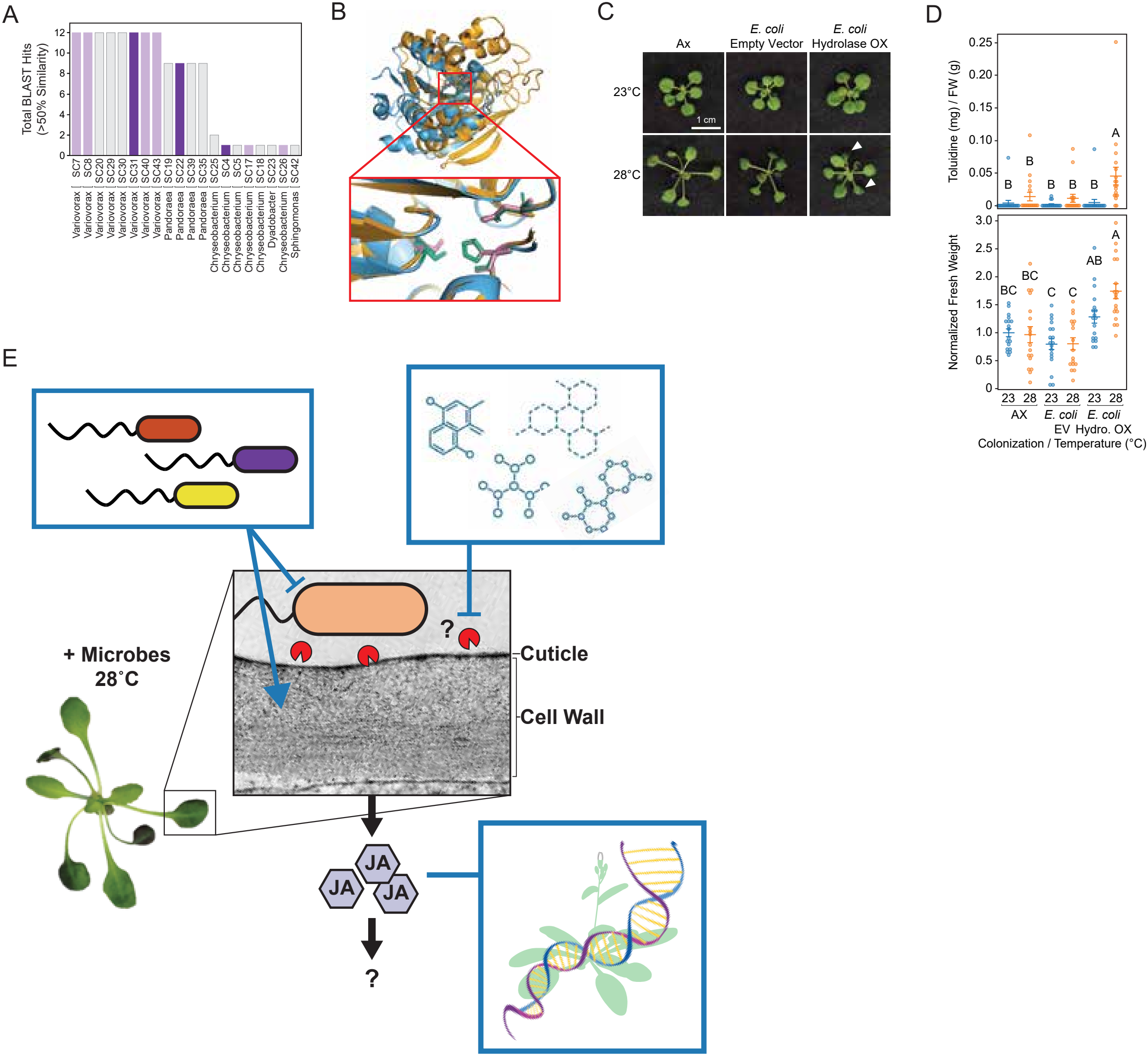
S-formylglutathione hydrolase gene is sufficient to induce cuticle damage at elevated temperature. (A) Results of BLAST search against SynCom genomes. Strain and genus are indicated on the x-axis. Y-axis indicates the number of query sequences with greater than 50% similarity matches in the corresponding genome. Dark purple bars indicate strains that induce significantly higher staining in colonized plants compared to uncolonized plants at 23°C. Lavender bars indicate strains that induce visible staining at 28°C. (B) Crystal structures of S-formylglutathione hydrolase from *Variovorax* sp. PAMC 28711 (PDB: 7YVT; gold) and the cutinase Cut2 from *Thermobifida fusca* (PDB: 5ZOA; blue). Structures are aligned by structural similarity with RMSD of 1.320 (160 to 160 atoms). Zoomed callout shows alignment of active sites with RMSD of 0.125 (17 to 17 atoms). Purple residues correspond to S-formylglutathione hydrolase. Green residues correspond to Cut2. (C) *A. thaliana* rosettes stained with 0.05% Toluidine Blue. Plants were uncolonized, colonized with *E. coli* carrying an empty vector, or colonized with *E. coli* expressing S-formylglutathione hydrolase from SC7 driven by the native promoter. Plants were grown on agar plates for 3 weeks at 23°C or 28°C. White arrows indicate stained leaves. Representative images from n = 3 experimental replicates, each with 6 plants per treatment condition. Scale bar = 1 cm. (D) Quantification of Toluidine Blue staining (top) and rosette fresh weight (bottom) from experiment represented in (C). Statistics: Two-way ANOVA, Tukey HSD. Toluidine Blue staining: Main effect of colonization at p = 0.0223; Main effect of temperature at p = 0.0009; Interaction effect of colonization x temperature at p = 0.0483. Rosette fresh weight: Main effect of colonization at p < 0.0001. n=3 experimental replicates with at least 6 plants per condition. Scatter points display the values for individual plants. Horizontal lines and error bars indicate means ± SEs; p < 0.05. Conditions not connected by the same letter are statistically significantly different. (E) Model of bacterial cutinase mechanism and corresponding plant cuticle and immune responses. Callout boxes show proposed options for blocking cuticle permeability phenotype and promoting temperature resilience in plants.

To explore further whether any taxa were keystone members of the community or performed roles as hub or connector taxa, we used co-abundance network analysis. We were particularly interested to know if significant taxa with low overall abundance filled key network roles. Overall, endophytic and total networks at standard temperature (23°C) had higher relative degree and betweenness centralities than networks at elevated temperature (28°C) (Figure 3J, Supp. Figures 7A-7B, 8A-8B, 9A-9B, 10A-10B, and Supp. Table 3). Total and endophytic networks changed differently in response to elevated temperature, with the total network showing a relative increase in closeness centrality and the endophytic network increasing relative neighborhood connectivity and clustering coefficient metrics (Figure 3J, Supp. Figures 7A-7B, 8A-8B, 9A-9B, 10A-10B, and Supp. Table 3). In both cases, these shifts could indicate changing microbial functions that impact overall network structure.

Intriguingly, taxa with significantly different abundance at elevated temperature (28°C) were not typically central to the co-abundance network in endophytic or total communities in either temperature condition (Supp. Figures 7C, 8C, 9C, 10C, and Supp. Table 3). Indeed, many of these taxa were either peripheral nodes or were not connected to any other nodes and therefore excluded from the networks (Supp. Figures 7C, 8C, 9C, 10C, and Supp. Table 3). Taxa from the same phylum did not cluster together in any network, suggesting that network architecture could be driven by function (Supp. Figures 7D, 8D, 9D, 10D, and Supp. Table 3). These data suggest that significant changes in abundance are not linked to network role.

However, some phyla were statistically more likely to be highly connected members of the network and play central roles such as hub or keystone taxa. For example, in endophytic communities at standard temperature Firmicutes were enriched for hub and keystone roles (Supp. Figures 7C-7F, and Supp. Table 4). At elevated temperature, Cyanobacteria had significantly higher degree and betweenness centralities, though this could be linked to a relatively few number of highly connected taxa (Supp. Figures 8C-8F, and Supp. Table 4). No phyla were enriched for hub and keystone roles in total communities at standard temperature; however, at elevated temperature, Firmicutes emerged as significantly enriched in keystone roles (Supp. Figures 9C-9F, 10C-10F, and Supp. Table 4).

This analysis highlighted an important phenomenon in community dynamics. Taxa filling key network roles in total and endophytic communities changed at elevated temperature (Figures 3K-3L). Indeed, network centrality metrics decreased for many taxa filling keystone, hub, and connector roles, leading to reclassification as peripheral nodes at elevated temperature (Figures 3K-3L). This was especially striking for the endophytic community where no new taxa filled the keystone role (Figure 3K). Notably, these central network roles were frequently filled by unrelated taxa at elevated temperature. For example, in the total community, hub taxa were predominantly Firmicutes at standard temperature and were replaced by Proteobacteria and Cyanobacteria at elevated temperature (Figure 3L). In contrast, Firmicutes showed increased betweenness centrality at elevated temperature, replacing Cyanobacteria and Proteobacteria as keystone taxa (Figure 3L).

Interestingly, ASVs that increase in network importance at elevated temperature were not necessarily significantly more abundant at elevated temperature (Figures 3M-3N, Supp. Figures 11A and 12A, and Supp. Table 5). Indeed, ASVs with significantly lower abundance were equally likely to have increased degree and betweenness centrality at elevated temperature for both endophytic and total communities (Figures 3M-3N, Supp. Table 5). However, ASVs with significant abundance changes in either direction were not enriched in any of the four quadrants of the change in degree x change in betweenness matrix, confirming that network importance was not caused by a dramatic increase in abundance and suggesting that species with low abundance are not automatically key members of the community (Figures 3M-3N, Supp. Table 5). One exception to this observation occurred in endophytic communities where ASVs with significantly lower abundance at elevated temperature were statistically more likely to show an increase in degree (Figure 3M, Supp. Table 5). This could suggest that endophytic communities, which are less diverse and generally less abundant than epiphytic communities, rely more on the functions of keystone microbiota.

Phylum membership was also a poor indicator of network importance as no phyla were enriched in endophytic or total communities across the change in degree x change in betweenness matrix (Supp. Table 5). We did detect significant changes in network metric ranks for some phyla in endophytic and total communities at elevated temperature; however, the magnitude of these changes was extremely small (Supp. Figures 11B and 12B, Supp. Table 5). This suggests that while endophytic and total microbial networks shift dramatically at elevated temperature with unrelated taxa filling critical network roles, no one phylum becomes suddenly more central to network structure.

Curiously, we noted that only a small portion of ASVs were shared between standard and elevated temperature networks for both endophytic and total communities (Supp. Figures 11C and 12C, Supp. Table 3). This led us to ask whether certain phyla were significantly more likely to drop out of the networks at elevated temperature. Similarly, we wondered if ASVs that were lost from networks at elevated temperature were more likely to be those performing key network roles at standard temperature. While no phyla appeared to significantly drop out in endophytic networks, some phyla did show clearly reduced presence in the elevated temperature network, and Firmicutes were significantly enriched (Supp. Figure 11D, Supp. Table 5). In the total network, several phyla were enriched at elevated temperature, while Proteobacteria were significantly depleted (Supp. Figure 12D, Supp. Table 5). Across endophytic and total communities, there was a trend for keystone species to drop out of the shared networks and for connector species to be retained (Figures 3O-3P, Supp. Table 5). Indeed, in total communities, retention of connector species was statistically significant (Figure 3P, Supp. Table 5). These data highlight the importance of individual community members to overall network architecture and imply that changes in molecular function rather than abundance could be driving network shifts.

Together, these results show that while some taxa play critical roles in community structure, changes in abundance may not be the driving force behind the cuticle permeability phenotype or other changes to the leaf surface. Instead, bacteria within the community may alter their transcriptional, metabolic, or secretion profiles at elevated temperature in ways that change their interaction with each other and with leaf surfaces. These functional bacterial differences may then interact further with altered plant responses at elevated temperature with colonization to produce the emergent properties shown here.

### Individual members of a synthetic community compromise cuticle integrity at elevated temperature

We observed increased cuticle permeability at elevated temperature with colonization of a 48-member synthetic bacterial community as well as a natural community (Figures 1B and 1D). To determine by which mechanism bacterial communities compromise barrier function, we leveraged the genetic and practical attributes of the synthetic community. First, we were curious to know if any individual members of the synthetic community were able to increase cuticle permeability at elevated temperature. Using individual inoculations in all four experimental conditions followed by toluidine blue staining, we identified 22 synthetic community members that increased cuticle permeability at elevated temperature (Figure 4A, Supp. Figure 13A). Of these, 9 members increase permeability significantly more than the axenic control at elevated temperature (Figure 4A, Supp. Figure 13A). The remaining 13 visually reproduced the toluidine staining phenotype (Figure 4A, Supp. Figure 13A). Interestingly, these 22 members are not limited to a single genus and include species from *Achromobacter, Chryseobacterium, Novosphingobium, Paenibacillus, Pandorea, Rhizobium, Stenotrophomonas,* and *Variovorax* genera.

To test whether these 22 members were required and/or sufficient to increase cuticle permeability, we inoculated *A. thaliana* with the full 48-member community, the 9 significant members, the 22 members with visible staining, or the 48-member community minus these two subsets. Inoculating with the 22 strains leading to visible staining resulted in significantly more staining than the complete synthetic community (Figure 4B, Supp. Figure 14A). Removing only the 9 with significant staining did not reduce the phenotype in *A. thaliana*; however, removing all those with visible staining significantly decreased the staining phenotype compared to the full community (Figure 4B, Supp. Figure 14A). Notably, removing all 22 members with visible staining did not completely eliminate the toluidine blue phenotype, though the remaining staining was not statistically significantly higher than the axenic control (Figure 4B, Supp. Figure 14A). These data suggest that higher order interactions may contribute to increased cuticle permeability, both positively and negatively.

With respect to rosette biomass, 23 members significantly promote growth when inoculated individually compared to the axenic control at standard temperature (Figure 4A, Supp. Figure 13A). One *Stenotrophomonas* strain promoted growth only at standard temperature (23°C), while 7 strains promoted growth only at elevated temperature (Figure 4A, Supp. Figure 13A). Many strains promoted growth at both standard and elevated temperature, and as with the staining phenotype, growth promoting strains represented a wide range of genera (Figure 4A, Supp. Figure 13A). Synthetic community members that led to toluidine blue staining were statistically more likely to promote growth (p=0.043 by Fisher Exact test); however, the two emergent phenotypes did not perfectly align (Figure 4A, Supp. Figure 13A). Indeed, synthetic community members SC23 and SC24, which are a *Dyadobacter* species and *Achromobacter xylosoxidans* respectively, dramatically promote growth at both temperatures but do not lead to toluidine blue staining.

Inoculations with all synthetic community subsets led to an increase in rosette biomass (Figure 4B, Supp. Figure 14A). At standard temperature, inoculation promoted growth to the same level regardless of subset (Figure 4B, Supp. Figure 14A). As we found with the full community, the 9-member and 22-member subsets as well as the full community minus the 9-member subset promoted growth at elevated temperature beyond that seen at standard temperature (Figure 4B, Supp. Figure 14A). This interaction effect was only significant for the full and 9-member communities (Figure 4B, Supp. Figure 14A). Interestingly, the full community minus the 22 members that visibly stain appeared to completely lose the temperature x microbiome interaction effect on plant growth as rosette biomass was equivalent across temperatures (Figure 4B, Supp. Figure 14A). This may suggest that the missing members in this subset predominately contribute to the emergent plant growth promotion phenotype.

Next, we asked whether taxa increased cuticle permeability through the same or different mechanisms. Average nucleotide identity analysis revealed that the genomes of members that led to staining or that increased rosette biomass were largely different from each other (Figure 4C). In some cases, for example within the *Variovorax* genus, strains of the same genus that resulted in staining or increased biomass were actually less similar to each other than to other members of the genus (Figure 4C). Despite this, comparative genomics did reveal clusters of orthologous genes associated with staining and growth promoting phenotypes (Figure 4D, Supp. Table 6). For example, in the 9-member subset with significant staining 42 gene clusters were shared by at least 5 strains, with 13 of those shared between 7 strains and 1 shared between 8 strains (Supp. Figure 15A). In the 22-member subset with visible staining, 25 clusters were shared by at least 11 strains, with 5 shared between 17 strains and 1 shared between 19 strains (Supp. Figure 15B). In both subsets, shared clusters represented diverse functional categories spanning metabolism, information storage and processing, cellular processes and signaling (Supp. Table 6).

We observed similar trends for shared gene clusters among strains that promoted rosette biomass (Supp. Figures 15C and 15D). Strains that promoted growth at standard temperature shared 83 gene clusters, with 38 of these shared by more than half of the strains in this category and 1 shared by all but one strain (Supp. Figure 15C). Strains promoting growth at elevated temperature shared 30 gene clusters, with 2 clusters shared between 19/22 strains (Supp. Figure 15D). These data suggest that some strains may be using the same genetic mechanisms to increase cuticle permeability or promote plant growth, but because no gene clusters are shared between all members of a subset there are likely many mechanisms by which bacteria perform these functions.

Shared gene clusters were mapped to Clusters of Orthologous Genes (COGs) terms, and shared COGs were compared across subsets (Supp. Tables 7 and 8). A COG was counted as present in the subset if it was present in at least half of the corresponding synthetic community members. No COGs were completely absent from the subsets with no staining phenotype or no growth promotion; therefore, we considered COGs present in fewer than 30% of these subset strains as missing. With these criteria, we identified 19 COGs unique to the visual and significant staining subsets, 4 COGs unique to the visual staining subset, and 32 COGs unique to the significant staining subset (Figure 16A, Supp. Table 7). In the growth promoting subset, we identified 7 COGs unique to growth promoting strains at standard and elevated temperature, 23 COGs unique to growth promoting strains at standard temperature, and 2 COGs unique to growth promoting strains at elevated temperature (Figure 16B, Supp. Table 8). We did not detect any enriched COG functions or pathways among the shared COGs unique to staining or growth-promoting strains (Supp. Table 9); however, among the clusters unique to stained strains we did find many gene clusters involved in carbohydrate transport and metabolism, including ABC-type xylose transport components XylF and XylH (Supp. Table 9). Similarly, in clusters unique to growth promoting strains, we found gene clusters involved in nutrient acquisition and possibly plant cell wall interactions including L-rhamnose mutarotase and multiple iron transport and metabolism genes (Supp. Table 9). These results suggest that there are likely many mechanisms through which synthetic community members impact growth and cuticle phenotypes at elevated temperature.

### S-formylglutathione hydrolase is sufficient to induce cuticle damage at elevated temperature

Many fungi and necrotrophic pathogens secrete cutinase enzymes to degrade the cuticle barrier and gain access to the inner leaf tissue. Therefore, in addition to our untargeted comparative genomics approach, we asked whether any bacterial synthetic community members encode and secrete cutinase enzymes that may break down the leaf cuticle barrier. Using the sequences of 21 bacterial cutinase genes with confirmed activity as queries in a BLAST search against the genomes of our synthetic community, we identified 20 synthetic community members that encode putative cutinase genes (Figure 5A, Supp. Table 10). Of these, 9 members also result in toluidine blue staining when inoculated individually and 3 led to significant staining (Figure 5A). Importantly, some synthetic community members that increase cuticle permeability do not contain any putative cutinase genes, which suggests that while cutinase enzymes may be one mechanism through which bacteria compromise cuticle integrity at elevated temperature, other mechanisms must also exist.

To explore potential cutinase activity, we focused on one synthetic community member, SC7, which is *Variovorax paradoxus.* BLAST results showed that in this member, 12 of the known cutinase sequences fell within the same region of the genome that encodes S-formylglutathione hydrolase (Figure 5B). While S-formylglutathione hydrolase was originally characterized for its role in detoxifying formaldehyde, subsequent studies have shown wider esterase activity. Further, the crystal structure of S-formylglutathione hydrolase from the related *Variovorax* sp. PAMC 28711 (PDB: 7YVT) shows remarkable similarity to the structure of the known cutinase cut2 from *Thermobifida fusca* (PDB: 5ZOA), with the active sites of the two enzymes showing a RMSD of 0.125 Å (Figure 5B). These data suggest that S-formylglutathione hydrolase may have cutinase activity in *Variovorax paradoxus*.

To confirm the cutinase activity of this enzyme, we cloned S-formylglutathione hydrolase from *Variovorax paradoxus* (SC7) and overexpressed it in *E. coli*. We then asked whether colonization with the overexpressing strain was sufficient to increase cuticle permeability. Indeed, colonization with *E. coli* overexpressing the hydrolase resulted in toluidine blue staining, while the empty vector control was unable to compromise cuticle integrity (Figures 5C and 5D). Interestingly, similar to colonization with *Variovorax paradoxus*, staining only occurred under elevated temperature conditions (Figures 5C and 5D). Curiously, overexpression was also sufficient to increase rosette biomass noticeably at standard temperature and significantly at elevated temperature compared to the axenic control (Figure 5D).

## Discussion

Collectively, these results show that three-way interactions influence biomass and leaf surface properties in unexpected ways that we cannot predict from simpler two-way interactions. Increased cuticle permeability could allow greater leaf expansion and, therefore, overall rosette biomass. Indeed, our results suggest that pavement cells do expand more in the combined condition where cuticle permeability is increased. Surprisingly, changes in microbiota function, rather than plant developmental pathways, appear to drive increased permeability and subsequent epidermal structural changes. Breaks and cracks in the cuticle barrier observed in SEM images are particularly revealing and suggest that bacteria may begin physically breaking down the outer plant barrier at elevated temperature. Future work will examine whether this change in activity occurs so that bacteria may gain access to the leaf interior where stressful environmental conditions are slightly ameliorated, or whether cuticle-degrading activity is designed to facilitate nutrient release to the leaf surface.

In addition to exciting new emergent properties, we have shown that taxa abundance is not linked to importance in the community at elevated temperature. Indeed, hub and keystone taxa across endophytic and total communities were equally likely to increase or decrease in abundance at elevated temperature and were equally likely to have high or low relative abundance within the community. It would be interesting to ask, similarly, if synthetic community members that increase cuticle permeability or that increase growth have particular abundance patterns at elevated temperature relative to members without these activities. The finding that abundance and functional importance are unlinked is especially relevant given the number of microbiome publications that aim to draw functional importance from relative abundance data. Indeed, many recent microbiome publications are shifting the focus to microbial functional potential by examining biosynthetic gene clusters. This shows an important step towards fully understanding changes in microbiota functions; however, our data suggest that even this may not capture functional changes in the community across abiotic conditions. For example, many members of our synthetic community have predicted cutinase enzymes based on sequence similarity, but not all of these members have the capacity to increase cuticle permeability. This suggests that to fully understand changes in function and importance of individual microbiota members, genetic information must be coupled with functional assays.

Excitingly, we have also characterized a novel cutinase enzyme from bacteria and reveal a potential new layer of plant cuticle remodeling in response to abiotic conditions. The precise mechanisms of cuticle biosynthesis and remodeling have been elusive due to the complexity of the polymeric structures and the specific micro-conditions required for enzymatic function. Our data suggest that in addition to direct plant molecular mechanisms, cuticles can also be restructured via external microbial communities. Going one step further, plants may even select specific communities or impact microbial functions for the purpose of cuticle remodeling. Indeed, although we see an increase in permeability at elevated temperature, this effect may actually benefit the plant either by allowing increased transpiration through the leaf surface or by promoting leaf growth to expand the evaporative cooling potential. Further work is needed to untangle whether and how plants may leverage microbial functions as a way to flexibly adapt to changing environmental conditions. Nonetheless, this possibly has significant implications for engineering climate resilient crops.

## Supporting information

SuppFigure1

SuppFigure2

SuppFigure3

SuppFigure4

SuppFigure5

SuppFigure6

SuppFigure7

SuppFigure8

SuppFigure9

SuppFigure10

SuppFigure11

SuppFigure12

SuppFigure13

SuppFigure15

SuppFigure16

## Acknowledgments

We thank the MSU Research Technology Support Facility Genomics Core and the Duke University Sequencing and Genomic Technologies Core Facility for 16S and RNA sequencing; Alicia Withrow and Abby Vanderberg in the MSU Center for Advanced Microscopy for stunning TEM and SEM imaging; Ryan Johnson and the Biomass Analytical Core Facility at Michigan State University for their assistance analyzing plant cell wall composition; and the excellent Duke University Phytotron and Greenhouse staff for plant growth support. Funding for this work was provided through a National Science Foundation Postdoctoral Research Fellowship in Biology (Award 2208939) to H.M.M.; Cornell University to H.M.M.; and Duke University to S.Y.H. S.Y.H. is an Investigator at Howard Hughes Medical Institute.

## Author Contributions

H.M.M. and S.Y.H. designed the research. N.W. provided training for gnotobag experiments and assisted with experiments. L.W. designed and carried out experiments to construct *Variovorax paradoxus* gene knockout mutants and tested their activity *in planta*. J.G. provided substantial assistance carrying out experiments to screen synthetic community members for cuticle degrading activity and helped construct the *E. coli* overexpression mutant. R.R. designed and carried out experiments to quantify stomatal, pavement cell, and trichome density and analyzed the corresponding results. S.Y.H. supervised and provided feedback on the overall research design and provided critical feedback on the manuscript. H.M.M. carried out all other experiments and statistical analysis, supervised undergraduate research authors, prepared the figures and tables, and wrote the manuscript with input from all authors.

## Tables

### Materials and Methods

#### Resource Availability

##### Lead Contact

Further information and requests for resources generated in this publication should be directed to H.M.M. and S.Y.H.

##### Materials Availability

*E. coli* overexpression mutants and *V. paradoxus* knockout mutants generated in this study are available upon request.

##### Data and Code Availability

RNAseq data deposited in NCBI SRA, 16S data deposited in NCBI SRA

TEM and SEM images deposited in the Electron Microscopy Public Image Archive and BioImage Archive using the Recommended MetaData for Biological Images standard

Code available on GitHub

## Bacterial Strains, Synthetic Community Construction, and Culture Conditions

Synthetic community Col-0 (SynCom^Col-0^) was prepared by streaking each member from a glycerol stock onto R2A solid media (3.15 g/L R2A broth mix, Teknova CAT# R0005; 1.5% Agar) and incubating for 3-4 days at room temperature. Colonies were scraped from each plate and suspended individually in 200 µL of 10 mM MgCl_2_ using a clear 96-well plate. Optical density was measured at 600 nm (OD_600_) using a Spectramax Pro platereader. Suspensions were diluted to OD_600_ 0.3 in 300 µL of 10 mM MgCl_2_. To form the mixed community, 100 µL of each suspension was combined and the OD_600_ was adjusted to 0.01 for experiments on agar plates and 0.04 for experiments in peat-based gnotbiotic systems or Arabidopsis Mix potting soil (equal volumes of SureMix (Michigan Grower Products), perlite, and vermiculite). For plate-based assays, seeds were inoculated with 2 µL of the mixed community at the time of sowing. For gnotobiotic and potting soil-based assays, seeds were inoculated with 1 mL of the mixed community at the time of sowing. For individual inoculations, SynCom members were grown as above and diluted to OD_600_ 0.01 in 10 mM MgCl_2_. Seeds were inoculated with 2 µL of the individual community member at the time of sowing. For experiments with selected mixtures of community members, bacteria were streaked and incubated as described, diluted to OD_600_ 0.03, mixed in equal volumes, and diluted to OD_600_ 0.01 for plant inoculation.

*E. coli* DH5α carrying plasmid pET28-H12TEV (Addgene Plasmid #208635) and the *E. coli* mutant overexpressing S-formylglutathione from *Variovorax paradoxus* were grown at 37°C on solid or liquid LB media with Kanamycin (50 µg/mL). Liquid cultures were incubated with shaking (230 rpm).

## Plant Lines and Growth Conditions

For plate assays, Arabidopsis was grown on 30 mL of 1X LS with 1.5% agar in Percival growth chambers at 23°C or 28°C with 12L/12D, 100 µE light conditions and 60% relative humidity for 3-weeks in deep dish petri dishes (100 mm x 25 mm; Fisher CAT# FB0875711), unless otherwise noted. Seeds were sterilized for 6 hrs using chlorine gas, imbibed in 1 mL of sterile Milli-Q water, and vernalized at 4°C for 2 days. In a biosafety cabinet, approximately 12 seeds were sown on each plate using wide-orifice tips (Mettler Toledo CAT# 30389250). Water used for sowing was allowed to dry completely. As needed, seeds were inoculated with 2 µL of SynCom^Col-0^ or individual synthetic community members, as described above. Inoculation spots were allowed to dry completely. Plates were sealed with micropore tape (FisherScientific CAT# 50-283-1176) and placed horizontally or vertically in a growth chamber (Percival Scientific, SciBrite LED chamber with humidity control).

For potting soil-based assays, Arabidopsis was grown under 12L/12D, 100 µE light conditions on sterilized Arabidopsis mix at 23°C or 28°C with 60% relative humidity. Seeds were sown and thinned after 1 week such that there were 4 plants per pot. To inoculate the soil, 1 mL of soil slurry was added from the top to each pot at the time of sowing. To make the soil slurry, 1 g of natural soil was added to 20 mL of sterile Milli-Q water, mixed at 100-200 rpm for 20 min at room temperature, and strained through a 70 µm filter. Plants were grown for 4-5 weeks as indicated for specific experiments.

## Rosette Biomass Measurements

To measure rosette biomass, rosettes were separated from the roots using scissors. For fresh weight measurements, water droplets were removed from plants with a lint-free tissue, if needed, and weighed using a micro balance. For dry weight measurements, 4 holes were poked in the caps of 5 mL snap-cap tubes using a hot paper clip and tubes were massed. Rosette fresh weight was obtained and recorded before adding to the pre-massed tubes. Rosettes were added to the tubes and dried in an oven for 2 days at 150°F. Initial mass of the empty tube was subtracted from the final mass of the tube and dried rosettes to obtain rosette dry mass.

## Root Architecture Measurements

To quantify root architecture, Arabidopsis was grown vertically on square plates with ∼20 mL of 1X LS with 1.5% agar at 23°C or 28°C with and without SynCom^Col-0^ inoculation for 3 weeks. For each plate, 6 seeds were sown evenly spaced near the top to allow for maximum unimpeded root growth. Plates were imaged using a scanner (Epson Perfection V600 Color Photo, Image, Film, Negative & Document Scanner; Amazon CAT# B002OEBMRU). Primary and lateral roots were traced and measured using the semi-automated SmartRoot plugin in ImageJ (citation: https://smartroot.github.io/).

## Toluidine Blue Staining and Quantification

Arabidopsis was grown horizontally on plates at 23°C or 28°C with and without SynCom^Col-0^ inoculation for 3 weeks as described above. Plates were flooded with ∼60 mL of toluidine blue (0.05% w/v in water; Millipore Sigma CAT# 198161) for 5 min without shaking, ensuring plants were fully submerged in the stain. Plants were rinsed by flooding the plate with water to remove excess stain. Whole rosettes were removed from the plate, blotted with a lint-free tissue to remove surface water, imaged, and weighed. Cotyledons were removed and the remaining rosette was submerged in 500 µl dilute acetic acid (5% v/v in water). Samples were incubated at 4°C overnight to fully destain leaf tissue. 200 µl of the acetic acid solution was removed and added to a clear 96-well plate along with a standard curve of toluidine blue. For the standard curve, 0.05% toluidine blue (1X) was serially diluted in 5% acetic acid to make the following concentrations (w/v): 0.005% (0.1X), 0.004% (0.08X), 0.003% (0.06X), 0.002% (0.04X), 0.001% (0.02X), 0.0005% (0.01X), 0.00005% (0.001X), and 0% (5% acetic acid v/v in water). Absorbance was read at 623 nm using a Spectramax Pro platereader. Grams of toluidine in each sample was calculated using the standard curve and normalized to sample mass.

## TEM Sample Preparation and Imaging

Arabidopsis was grown horizontally on plates at 23°C or 28°C with and without SynCom^Col-0^ inoculation for 3 weeks as described above. Plates were stained with toluidine blue as described above. Leaves that stained were detached with scissors and a 2×2 mm square was cut using a razor blade. In samples that did not show any toluidine staining, leaves 1-4 were collected for TEM. Leaf squares were immediately submerged in 1.7 mL tubes containing fixative solution on ice (2% paraformaldehyde, 2.5% glutaraldehyde in 0.1M sodium cacodylate buffer, pH 7.4; Electron Microscopy Services CAT# 15960-01). To fix the samples, tubes were opened in a bell jar and a vacuum of 0.4 MPa was applied and released repeatedly until all leaf samples sank to the bottom of the tubes. Samples were then embedded in resin and thin-sectioned for imaging.

## SEM Sample Preparation and Imaging

Arabidopsis was grown horizontally on plates at 23°C or 28°C with and without SynCom^Col-0^ inoculation for 3 weeks and stained as described above. Leaves that stained were detached with scissors and a 4×4 mm square was cut using a razor blade. In samples that did not show any toluidine staining, leaves 1-4 were collected for SEM. Extreme caution was taken not to touch the top of the leaf section used for imaging to avoid damaging trichome and other surface features. Leaf squares were immediately submerged in 1.7 mL tubes containing fixative solution on ice (4% glutaraldehyde in 0.1M phosphate buffer, pH 7.3; Electron Microscopy Services CAT# 16539-60). Samples were fixed and prepared for imaging using the critical point drying method.

## Silwet L-77 Treatment

Arabidopsis was grown horizontally on plates at 23°C or 28°C with and without SynCom^Col-0^ inoculation for 3 weeks as described above. To test for surfactant sensitivity, plates were flooded with ∼40 mL of 0.015% (v/v) Silwet L-77 in 10 mM MgCl_2_, ensuring that plants were completely submerged. Plates were periodically swirled to gently release any trapped air bubbles. After 4 min, the surfactant solution was removed and plates were dried completely in a biosafety cabinet. Once no liquid remained on the seedlings, plates were re-sealed with micropore tape (FisherScientific CAT# 50-283-1176) and returned to the growth chamber.

## Cell Wall Composition Assay

Arabidopsis was grown horizontally on plates at 23°C or 28°C with and without SynCom^Col-0^ inoculation for 3 weeks and stained with toluidine blue as described above. Leaves that stained or leaves 1-4 were collected into a 5 mL tube with holes, and fresh weight and dry weight were measured as described above. Leaves were combined to obtain ∼60 mg of dry weight for analysis. Samples were submitted to the Michigan State University Biomass Analytical Chemistry Facility and extracted using the Alcohol Insoluble Residue method with enzymatic de-starching. Structural polysaccharides were quantified using mass spectrometry.

## Pleiotropic Stress Assay and Growth Conditions

Seedlings were grown for 3 weeks vertically on square plates with ∼20 mL of solid media or horizontally on 30 mL of solid media in deep dish petri dishes (100 mm x 25 mm; Fisher CAT# FB0875711) with or without SynCom^Col0^ at 23°C or 28°C. For square plates, 6 seeds were sown evenly spaced near the top to allow for maximum unimpeded root growth. For round plates, 12 seeds were sown evenly spaced on each plate. Plates contained 1X, 0.5X, or 0.25X LS with 1.5% or 0.8% agar to simulate combinations of nutrient- and drought-stress. Rosette, root, and staining phenotypes were measured as described above. Data were analyzed using a 2-way ANOVA, then subdivided by significant main effects and analyzed further with a post-hoc Tukey HSD test.

## RNA Sequencing and Data Analysis

Seedlings were grown vertically for 22 days on square plates with ∼20 mL of 1X LS with 1.5% Agar with or without SynCom^Col0^ at 23°C or 28°C. For each plate, 6 seeds were sown evenly spaced near the top to allow for maximum unimpeded root growth. Rosettes were separated from the roots and RNA was extracted separately for each rosette. RNA extract was combined for ∼6 rosettes and submitted for RNAseq as 1 replicate (3 replicates total were submitted). Plant tissue was flash-frozen in liquid nitrogen and ground to a powder using a GenoGrinder (500 bpm, 30 sec, 2 times). Total RNA was extracted using the Qiagen Plant RNeasy Mini Kit following the manufacturer’s protocol, including on-column DNase I digestion.

Downstream library preparation and sequencing was performed in the Michigan State University RTSF Genomics Core facility. Libraries were prepared using the Illumina Stranded mRNA Prep, Ligation kit with IDT for Illumina RNA UD Indexes, following the manufacturer’s recommendations. Completed libraries were QC’d using FastQC and quantified using a combination of Qubit dsDNA HS and Agilent 4200 TapeStation HS DNA1000 assays. The libraries were pooled in equimolar amounts and the pool quantified using the Invitrogen Collibri Quantification qPCR kit. The pool was loaded onto two (2) lanes of an Illumina S1 flow cell and sequencing was performed in a 1×100bp single end read format using a NovaSeq v1.5, 100 cycle reagent kit. Base calling was done by Illumina Real Time Analysis (RTA) v3.4.4 and output of RTA was demultiplexed and converted to FastQ format with Illumina Bcl2fastq v2.20.0. For mapping and downstream analysis, reads were cleaned and Illumina adapter sequences were removed using Trimmomatic. Reads were mapped to the TAIR10 Arabidopsis genome assembly using the STAR alignment program allowing only unique alignments. Read count tables were assembled using the featureCounts function from the Rsubread package in R.

Genes with fewer than 10 reads were removed from the analysis. Differential expression was determined using DESeq2 and annotations were mapped using AnnotationDbi and org.At.tair.db. Overall expression patterns between sample groups were visualized using PCA and heatmaps. Genes were clustered based on similar expression patterns across conditions using untargeted K means clustering or by using targeted, predefined patterns. For both targeted and untargeted approaches, abundance patterns for each cluster across conditions were visualized. Clusters were then analyzed for enriched GO terms using topGO. Individual genes were selected based on abundance pattern, significance, or GO enrichment. Additional packages used for visualization and downstream analysis included pheatmap, rlist, RColorBrewer, colorspace, dplyr, tidyr, ggplot2, Rgraphviz, scales, ggsignif, and tidyverse.

## Bacterial Load Quantification

Arabidopsis was grown on Arabidopsis mix potting soil and inoculated with soil slurry as described above. After 4 weeks, a plastic dome was used to cover the flat and increase humidity slightly. At 5 weeks, leaves were collected for bacterial load quantification. For endophytic microbiota samples, two leaves were collected, sterilized by submerging in 10% household bleach for 1 min, and rinsed twice by submerging in separate beakers of sterile Milli-Q water. Leaves were blotted dry on autoclaved paper towel, weighed, and submerged in 250 µL of 10 mM MgCl_2_ with autoclaved 3 mm zirconia beads (Glen Mills Inc. CAT# 7361-003000). For total microbiota samples, 1-2 leaves were collected, blotted dry on autoclaved paper towel, weighed, and submerged in 500 µL of 10 mM MgCl_2_ with autoclaved 3 mm zirconia beads (Glen Mills Inc. CAT# 7361-003000). SafeSeal 1.5 mL tubes (Fisher CAT# 72.695.500) were used to facilitate collection and downstream tissue disruption.

Plant tissue was ground in a GenoGrinder (500 strokes/min; 2 x 30 sec; SPEX Sample Prep) or a TissueLyser (25 Hz; 2 x 1 min; Qiagen) and centrifuged briefly to remove tissue from the tube caps. Total samples were diluted further 1:100 in 10 mM MgCl_2_. To measure colony forming units, 100 µL of each sample was spread using sterile 3 mm glass beads on R2A solid media (3.15 g/L R2A broth mix, Teknova CAT# R0005; 1.5% agar) in small petri dishes (60 mm x 15 mm; Fisher CAT# FB0875713A). Plates were incubated at room temperature for 2 days then moved to 4°C for 5 days to accommodate slow-growing microbiota members. Colony forming units were counted and normalized to fresh weight as a measure of bacterial load.

## 16S rRNA gene Sequencing and Data Analysis

Arabidopsis was grown and leaves were collected and sterilized as described for bacterial load quantification. After weighing, leaves were added to 2 mL impact-resistant tubes (USA Scientific CAT# 1420-9600) with autoclaved 3 mm zirconia beads (Glen Mills Inc. CAT# 7361-003000) and flash-frozen in liquid nitrogen. Tissue was ground to a powder using a GenoGrinder (500 strokes/min; 2 x 30 sec; SPEX Sample Prep) or a TissueLyser (25 Hz; 2 x 1 min; Qiagen), and samples were centrifuged briefly to remove sample tissue from the cap. DNA was extracted using the DNeasy PowerSoil Pro Kit (Qiogen CAT# 47016) following the manufacturer’s instructions. Samples were eluted in 50 µL of C6 buffer. The V4 hypervariable region of the 16S rRNA gene was amplified using the 515F/806R primer pair from the Earth Microbiome Project with Fluidigm common sequence adapters CS1/CS2 added to their 5’ ends. PNA clamps were used to reduce plant reads from chloroplasts and mitochondria (PNA Bio CAT# MP01-50 and PP01-50). No-template controls were included with each PCR run to ensure no environmental contamination occurred during sample preparation. The PCR amplification product was run on an agarose gel (1% w/v, 160 V, 1 h) and the band at ∼390 bp was excised and purified using the Zymoclean Gel DNA Recovery Kit (Fisher Scientific CAT# D4008) following the manufacturer’s instructions. Samples were eluted in 17 µL of elution buffer. DNA concentration was measured using the Quant-iT PicoGreen dsDNA Assay Kit (Fisher Scientific CAT# P7589) in black 96-well plate (Corning Life Sciences CAT# 3991) following the manufacturer’s instructions.

Samples were submitted to the Michigan State University RTSF Genomics Core for sequencing. The Genomics Core performed secondary PCR using dual indexed, Illumina compatible primers which target the Fluidigm CS1/CS2 oligomers at the ends of the primary PCR products. Amplicons were batch normalized using Invitrogen SequalPrep DNA Normalization plates and recovered product was pooled. The pool was QC’d and quantified using a combination of Qubit dsDNA HS, Agilent 4200 TapeStation HS DNA1000 and Invitrogen Collibri Library Quantification qPCR assays. The pool was loaded onto 2 Illumina MiSeq v2 Standard flow cell and sequencing was carried out in a 2 x 250 bp paired end format using a MiSeq v2 500 cycle reagent cartridge. Custom sequencing and index primers complementary to the Fluidigm CS1 and CS2 oligomers were added to appropriate wells of the reagent cartridge. Base calling was done by Illumina Real Time Analysis (RTA) v1.18.54 and output of RTA was demultiplexed and converted to FastQ format with Illumina Bcl2fastq v2.20.0.

Reads were taxonomically assigned using QIIME2 v 2023.2 and the SILVA 138 SSU Ref NR 99 database. Assignment was completed following the QIIME2 Moving Pictures Tutorial on the Duke Compute Cluster using a Bash script. Briefly, primer sequences were trimmed using Cutadapt, denoised with DADA2, and assigned using the QIIME2 sklearn classifier. Mitochondrial and chloroplast reads were removed. Rooted and unrooted phylogenetic trees were generated using MAFFT and FastTree. All downstream analysis was completed in R. QIIME2 objects were converted to Phyloseq objects using qiime2r v 0.99.6. ASVs found in sample blanks were removed from all samples and samples were separated into endophytic and total microbiota subsets using phyloseq v 1.50.0. ASVs with no reads in any sample after subsetting were removed from that subset. ASVs present in fewer than half of the sample replicates were removed from the analysis. Endophytic samples were rarefied to a depth of 3000 reads per sample, and total samples were rarefied to a depth of 10,000 reads per sample to retain 90% and 92%, respectively, using the vegan v 2.7-1 package. Observed, Shannon, and Inverse Simpson alpha diversity metrics and unweighted and weighted UniFrac beta diversity metrics were calculated and plotted with phloseq v 1.50.0.

Differential abundance analysis was completed using DESeq2 v 1.46.0 after converting phyloseq objects to DESeq2 objects. A pseudocount of 1 was added to all samples to avoid errors due to the presence of zeroes. Experimental replicate was entered as a covariate in the design formula to control for batch effects. Main effect of temperature was extracted from the model. Additional packages used for visualization and downstream analysis included tidyverse, plyr, dplyr, readxl, readr, purr, pheatmap, rlist, RColorBrewer, colorspace, microbiome, microbiomeutilities, ggpubr, DT, and data.table.

## BLAST Analysis

Amino acid sequences from bacterial enzymes with known cutinase, lipase, or esterase activity were collected from the literature and used as queries against the assembled genome sequences of SynCom^Col-0^. Using NCBI BLAST+ tools, the SynCom^Col-0^ genomes were used to define a custom database for tblastn. The search was completed on the Duke Compute Cluster in Bash. BLAST hits with greater than 50% sequence identity were tallied for each input query and hits for all input queries were summed for each SynCom^Col-0^ member in R using dplyr, tidyr, and stringr packages. Query sequences with references are listed in Table XXX.

## Overexpression Cloning and Bacterial Transformation

The putative cutinase gene overexpression construct was made using the Gibson assembly method. To amplify the putative cutinase insert, *Variovorax paradoxus* (SynCom^Col-0^ member 7) was streaked from a glycerol stock onto R2A solid media (3.15 g/L R2A broth mix, Teknova CAT# R0005; 1.5% Agar) and incubated at 28°C for 2 days. Single colonies were selected and used to inoculate five 5 mL R2A liquid cultures (3.15 g/L R2A broth mix, Teknova CAT# R0005). Cultures were incubated at 28°C overnight with shaking (230 rpm). Genomic DNA was extracted from each overnight culture using the Wizard Genomic DNA Purification Kit (Promega CAT# A1125) according to the manufacturer’s instructions. The putative cutinase gene was amplified using F_pET28a_VariovoraxHydrolase and R_pET28a_VariovoraxHydrolase primers, which are designed to amplify 500 bp upstream and downstream of the putative cutinase start and stop sites and include ∼30 bp overhangs to match the insertion site on overexpression plasmid pET28-H12TEV (Addgene Plasmid #208635). Amplification was performed using a 3-step PCR program and Phusion Flash High-Fidelity PCR Master Mix (ThermoFisher CAT# F548L) according to the manufacturer’s instructions. The PCR product was run on an agarose gel (1% w/v) and the band at 1,931 bp corresponding to the potential cutinase with added plasmid overhangs was purified using the Zymoclean Gel DNA Recovery Kit (Fisher Scientific CAT# D4008). To ensure sufficient yield, amplicons from multiple PCR reactions were combined in one Zymo-Spin Column after melting gel slices in ADB. Downstream purification steps were carried out following the manufacturer’s instructions. DNA concentration was measured using a Nanodrop.

To prepare the vector backbone, *E. coli* DH5α carrying plasmid pET28-H12TEV (Addgene Plasmid #208635) was streaked from a glycerol stock onto LB solid media with kanamycin (50 µg/mL) and incubated at 37°C overnight. Single colonies were selected and used to inoculate five 5 mL LB liquid cultures with kanamycin (50 µg/mL). Liquid cultures were incubated at 37°C overnight with shaking (230 rpm). Plasmid pET28-H12TEV was extracted from the overnight cultures using the Wizard Plus SV Minipreps DNA Purification System (Promega CAT# A1465). Multiple cultures were combined to obtain sufficient plasmid concentration. DNA concentration was measured using a Nanodrop. The plasmid was linearized using EcoR1-HF (NEB CAT# R3101) following instructions from the manufacturer. Remaining PCR components were removed from the linearized plasmid using the QIAquick PCR Purification Kit (Qiagen CAT# 28104) and the concentration was measured using a Nanodrop.

The putative cutinase insert was ligated into the pET28-H12TEV backbone using the Gibson assembly method and NEBuilder HiFi DNA Assembly Master Mix (NEB CAT# E2621L), following instructions from the manufacturer. Plasmid and insert were combined in a 1:2 ratio using the protocol suggested by the NEBbuilder Calculator. 10% of the assembled product was used to transform chemically competent *E. coli* DH5α. Transformants were plated on LB with kanamycin (50 µg/mL) and incubated at 37°C overnight. Single colonies (∼20) were selected and re-streaked on LB with kanamycin (50 µg/mL) and incubated at 37°C overnight. Isolates were checked for successful transformation using colony PCR with Phusion Flash High-Fidelity PCR Master Mix (ThermoFisher CAT# F548L), following the manufacturer’s instructions, and primers F_pET28a_EcoR1 and R_pET28a_EcoR1, which were designed to amplify 326 bps from unsuccessful transformants and 2257 bps from successful transformants. Successful transformants were used to inoculate 5 mL LB liquid cultures with kanamycin (50 µg/mL). Liquid cultures were incubated at 37°C overnight with shaking (230 rpm), the newly assembled plasmid was purified using the Wizard Plus SV Minipreps DNA Purification System (Promega CAT# A1465), and the plasmid samples were sequenced to confirm successful transformation.

## Supernatant Concentration and Application

For *Variovorax paradoxus* (SynCom^Col-0^ member 7), bacteria was streaked from a glycerol stock onto R2A solid media (3.15 g/L R2A broth mix, Teknova CAT# R0005; 1.5% Agar) and incubated at room temperature for 4 days. Actively growing colonies were scraped from the plate, suspended in 250 mL of R2A liquid media (3.15 g/L R2A broth mix, Teknova CAT# R0005), and incubated at either 23°C or 28°C overnight with shaking (230 rpm). For the full SynCom^Col-0^, strains were streaked on R2A solid media (3.15 g/L R2A broth mix, Teknova CAT# R0005; 1.5% agar) and incubated for 4 days at room temperature. Colonies were scraped from each plate and suspended individually in 200 µL of 10 mM MgCl_2_. All members were diluted to OD_600_ 0.3 in 10 mM MgCl_2_ and 100 µL of each suspension was combined to form the SynCom^Col-0^. 1 mL of this mixture was used to inoculate 250 mL of R2A liquid media (3.15 g/L R2A broth mix, Teknova CAT# R0005), and the new 250 mL cultures were incubated at either 23°C or 28°C overnight with shaking (230 rpm).

For *Variovorax paradoxus* and SynCom^Col-0^ cultures, cells were pelleted in an Eppendorf (rotor; 2700 x g; 45 min) until culture supernatants were clear. Supernatant was collected and filtered (0.22 µm PES, Fisher Scientific CAT# FB12566502) to remove any remaining bacterial cells. Supernatant was concentrated in two steps to produce 2 fractions for each culture supernatant. First, filtered supernatants were added in 15 mL increments to a 50 mL Amicon centrifugal filter unit (50 kDa molecular weight cutoff, Millipore CAT# UFC9050) and centrifuged to concentrate in an Eppendorf (rotor; 3000 x g; 10 min). Centrifugation continued until all the supernatant had been concentrated for each culture. Flow through containing all supernatant molecules less than 50 kDa was collected after each spin in a sterile glass bottle and stored at 4°C. Sterile 10 mM MgCl_2_ was added to the top portion of each centrifugal filter unit to bring the final concentrated volume to 1 mL and resuspend any material that was pelleted on the filter. This concentrate was then transferred to a 50 mL Amicon centrifugal filter unit (100 kDa molecular weight cutoff, Millipore CAT# UFC9100) and centrifuged to concentrate in an Eppendorf (rotor; 3000 x g; 30 min) until only 100-200 µL remained in the upper portion of the tube. Flow through was collected into a sterile 1.7 mL snap cap tube as the 50-100 kDa supernatant fraction. Retentate was brought to a final volume of 1 mL using sterile 10 mM MgCl_2_, pipetting to resuspend any pelleted material, and collected into a sterile 1.7 mL snap cap tube as the >100 kDa supernatant fraction.

Protein concentrations of the 50-100 kDa fraction and the >100 kDa fraction were measured using a Bradford assay by adding 5 µL of each fraction to 150 µL of the Bradford reagent (Bio-Rad Laboratories CAT# 500-0205). Absorbance was measured at 595 nm and compared to a standard curve to calculate protein concentration. Each sample was measured in duplicate. Samples were diluted to 20 µg/mL with sterile 10 mM MgCl_2_ for use in plant assays. For plant assays, 2 uL of the concentrated supernatant was added directly to seeds at the time of sowing. Plants were grown on plates at 23°C and 28°C and stained with toluidine blue as described in the sections above.

## Quantification and Statistical Analysis

Statistical tests were performed in R or using the JMP Pro 17 software. Root architecture measurements, TEM, and SEM measurements were performed in FIJI and analyzed further in JMP Pro 17. All experiments were repeated at least 3 times with 6-8 plants per experimental replicate. Specific tests and parameters are indicated in the figure legends and detailed methods. Generally, for all 2×2 designs (i.e. two temperatures and two colonization conditions), a 2-way ANOVA was performed with temperature and colonization as categorical variables followed by a Tukey HSD post-hoc test with p = 0.05, as appropriate.

For toluidine blue measurements after single bacterium inoculations, 4 SynCom^Col-0^ members were tested in each experimental replicate with a paired axenic control. Toluidine blue absorbance measurements were normalized to seedling fresh weight, and these values were additionally normalized to the 23°C axenic control to allow comparisons between all experimental replicates. Samples were compared using a 2-way ANOVA, with temperature and colonization as categorical variables, followed by a Tukey HSD post-hoc test with p = 0.05. Scatter points indicate normalized values for each plant used in each experiment. Box plots error bars indicate standard error.

TEM images were used to measure cuticle and cell wall thickness manually in FIJI. Densitometry was measured in FIJI by drawing a line across SEM images to quantify topography. At least 30 measurements were taken for each image and averaged. Scatter points indicate the average measurement for each image. Measurements were compared across conditions using a 2-way ANOVA, with temperature and colonization as categorical variables, followed by a Tukey HSD post-hoc test, as appropriate, with p = 0.05.

For RNA sequencing and 16S rRNA sequencing, differential expression or abundance was determined using the negative binomial distribution and generalized linear model in DESeq2. Main effects of temperature and colonization were included in the design matrix as well as the interaction between temperature and colonization. Full interaction effect as well as interaction only was analyzed; however, the full interaction was used to filter for significance in downstream clustering and enrichment analyses. Variance stabilized data was used for Principal Components Analysis. Normalized data output from DESeq2 was used in all other downstream analyses.

Bacterial colony forming unit counts were log transformed to approximate normality. Log-transformed counts were then normalized to the 23°C control to allow comparisons across experimental replicates. Log-transformed, normalized data were then compared using a 2-way ANOVA followed by a Tukey HSD post-hoc test, as described above.

## Data Presentation and Visualization

Plots were constructed using R or JMP Pro 17. Plot appearance was customized further using Adobe Illustrator. Plant images and microscopy images were carefully selected to represent the observed phenotypes.

## Supplemental Information

### Figures

#### Tables

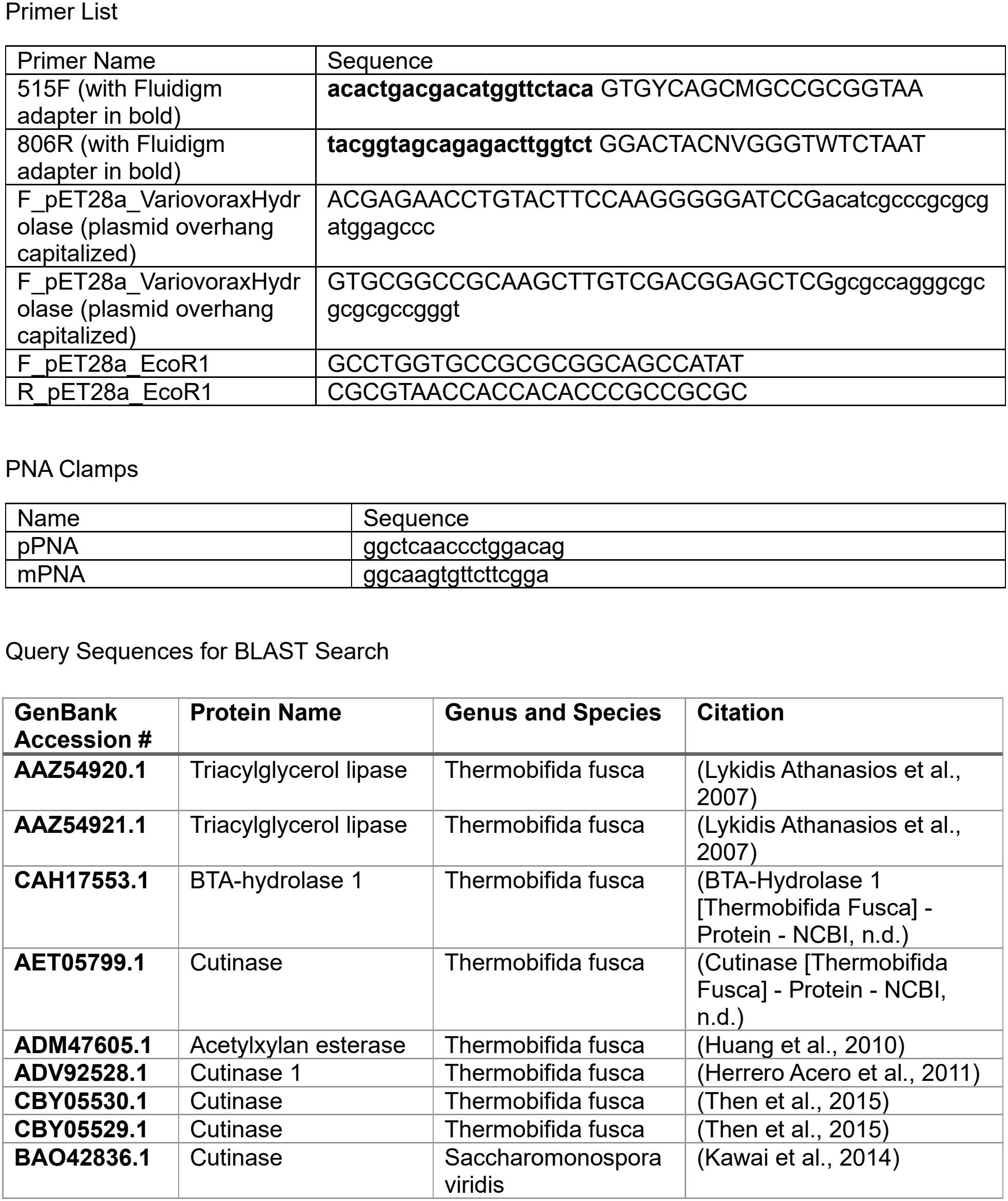
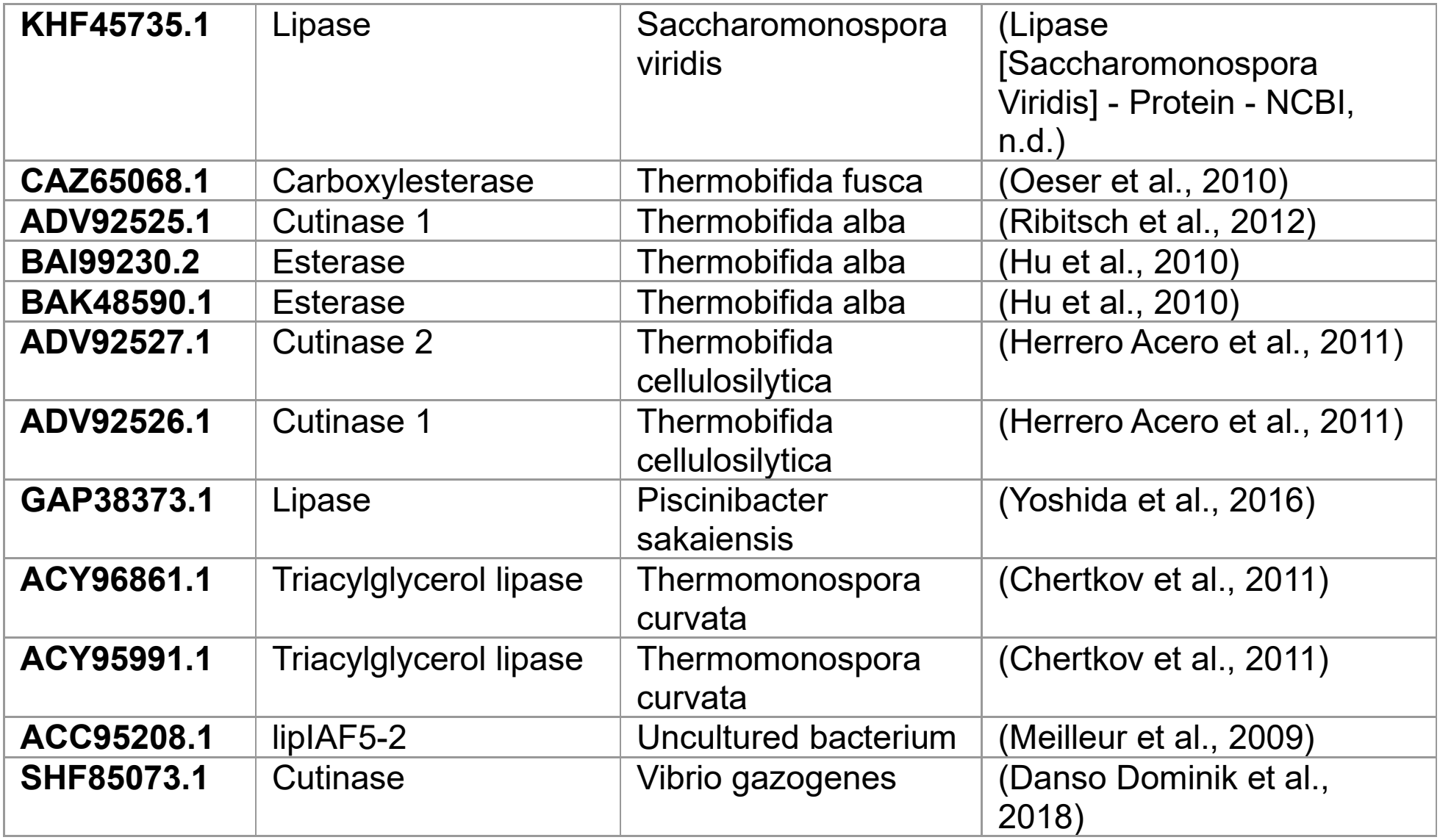

