## Supplementary material for "Emergent plant-microbiome interactions impact plant health at elevated temperature": SuppFigure1

### Supp. Figure 1. Combined effects of elevated temperature and microbiota colonization result in emergent root and shoot phenotypes.

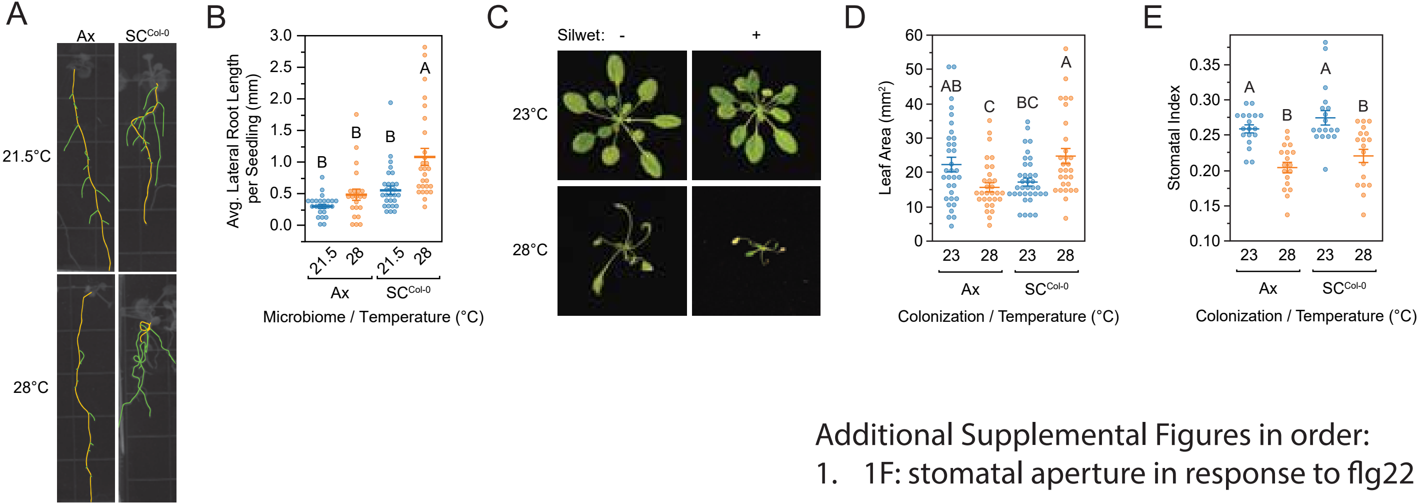


Additional Supplemental Figures in order:

1. 1F: stomatal aperture in response to flg22
