## Supplementary material for "Emergent plant-microbiome interactions impact plant health at elevated temperature": SuppFigure2

### Supp. Figure 2. Cuticle-related genes change unpredictably under combined colonization and temperature conditions.

A

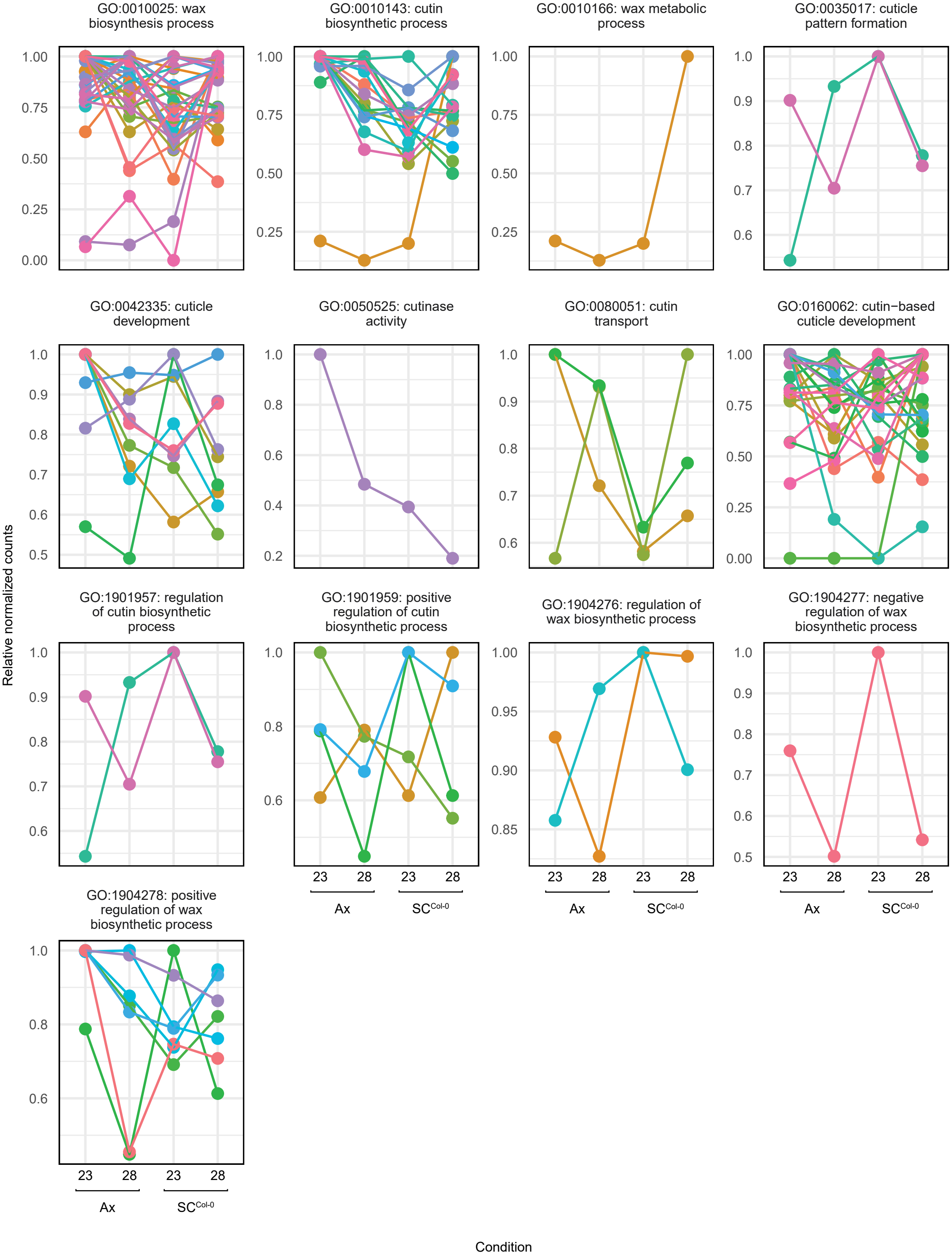
