## Supplementary material for "Emergent plant-microbiome interactions impact plant health at elevated temperature": SuppFigure3

### Supp. Figure 3. Enrichment analysis reveals unexpected links between defense- and wounding-related pathways, cuticle permeability, and growth promotion.

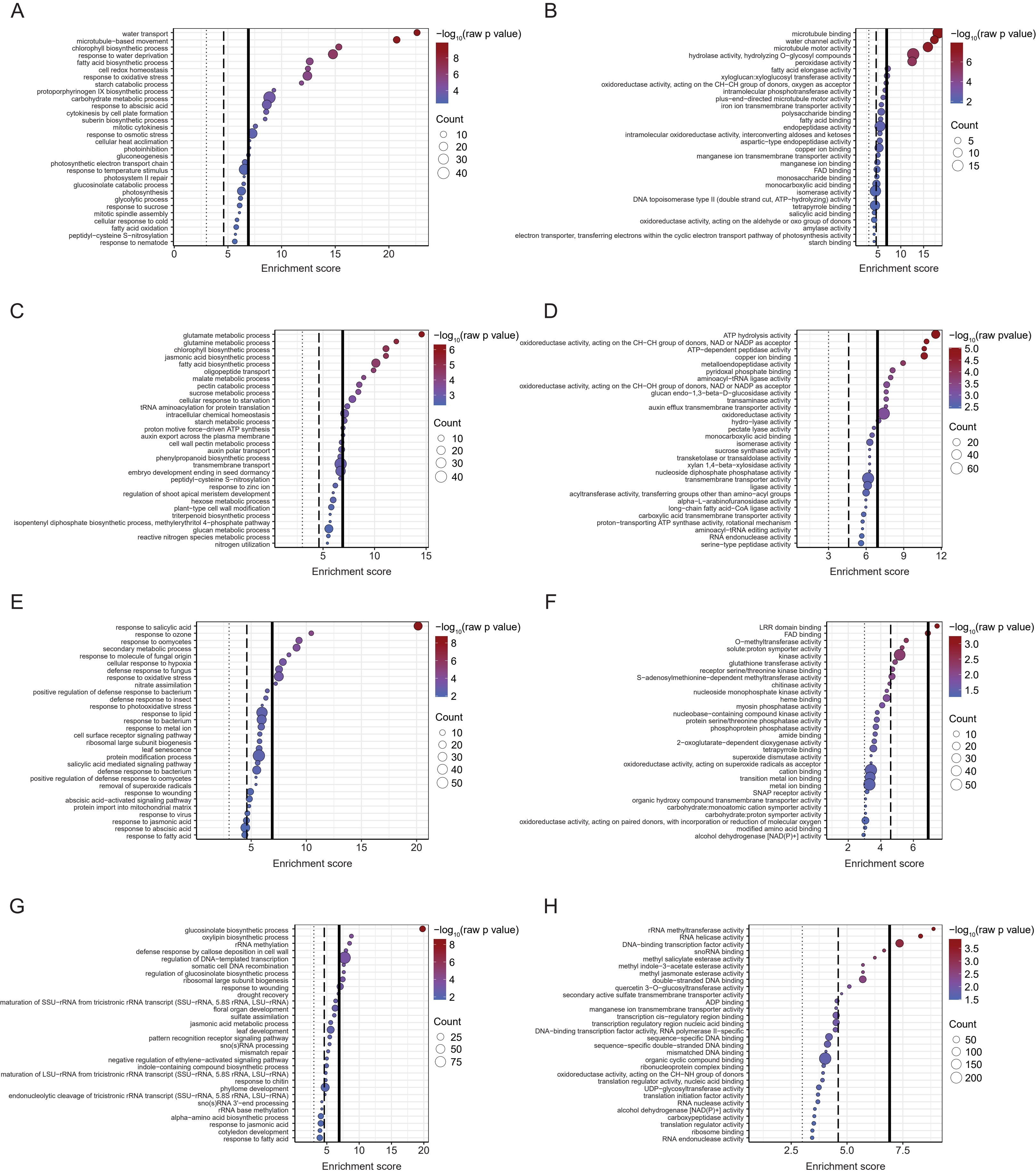
