## Supplementary material for "Emergent plant-microbiome interactions impact plant health at elevated temperature": SuppFigure4

### Supp. Figure 4. Beta diversity metrics do not reveal large changes in community structure due to temperature.

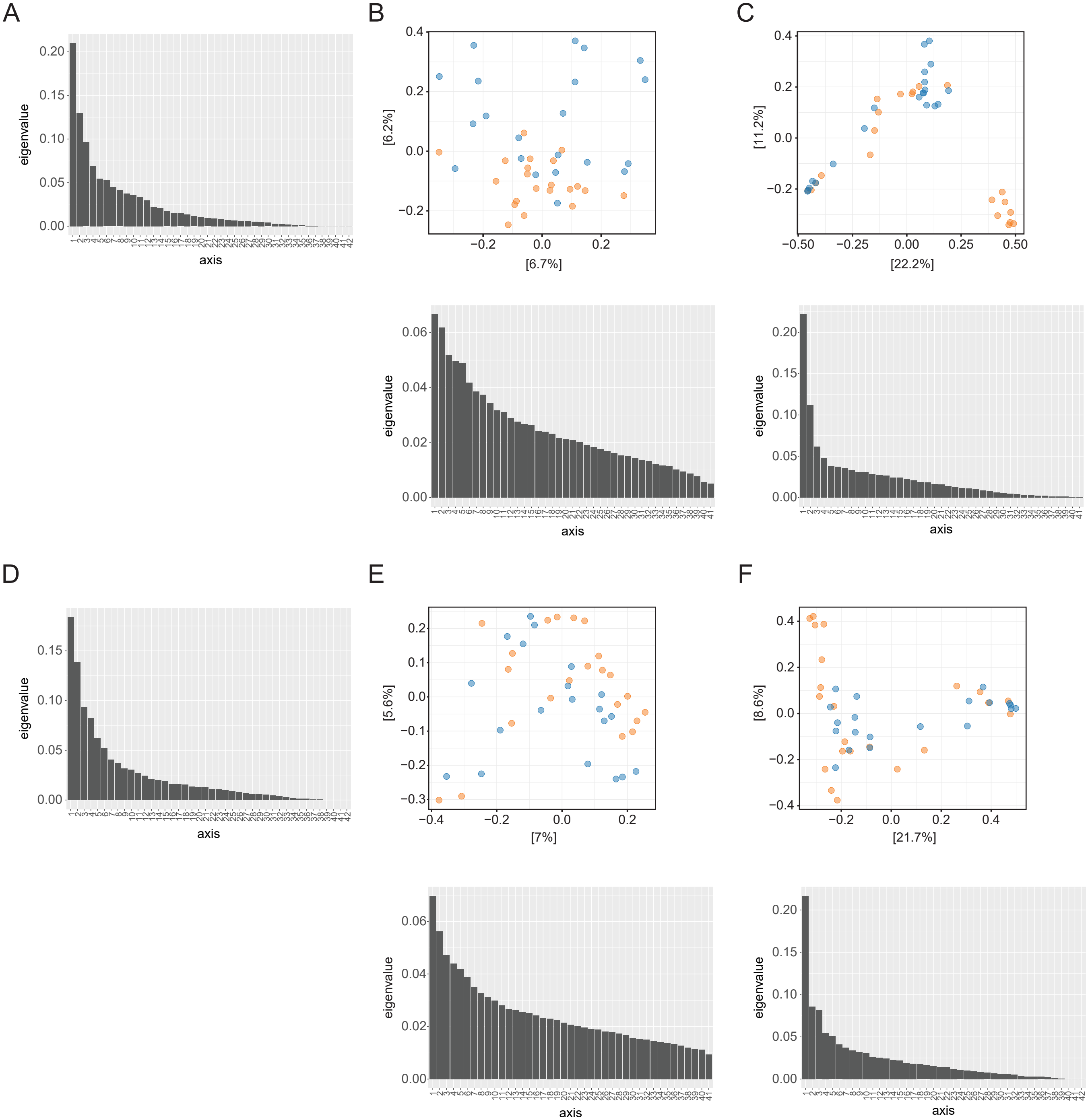
