## Supplementary material for "Emergent plant-microbiome interactions impact plant health at elevated temperature": SuppFigure5

### Supp. Figure 5. ASVs with low overall abundance are more likely to change abundance at elevated temperature.

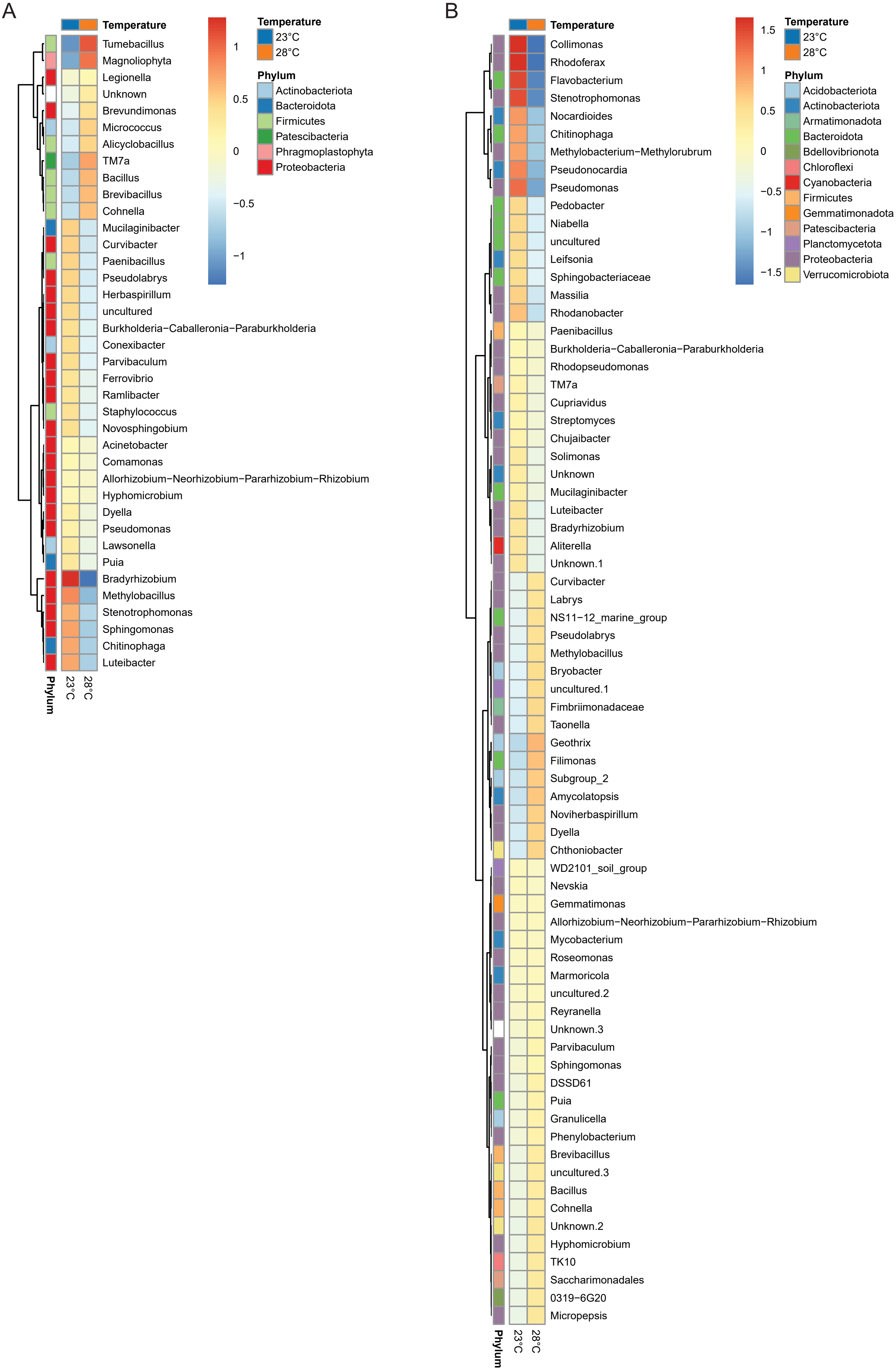
