## Supplementary material for "Emergent plant-microbiome interactions impact plant health at elevated temperature": SuppFigure6

### Supp. Figure 6. Phyla respond differently to elevated temperature in endophytic and total communities.

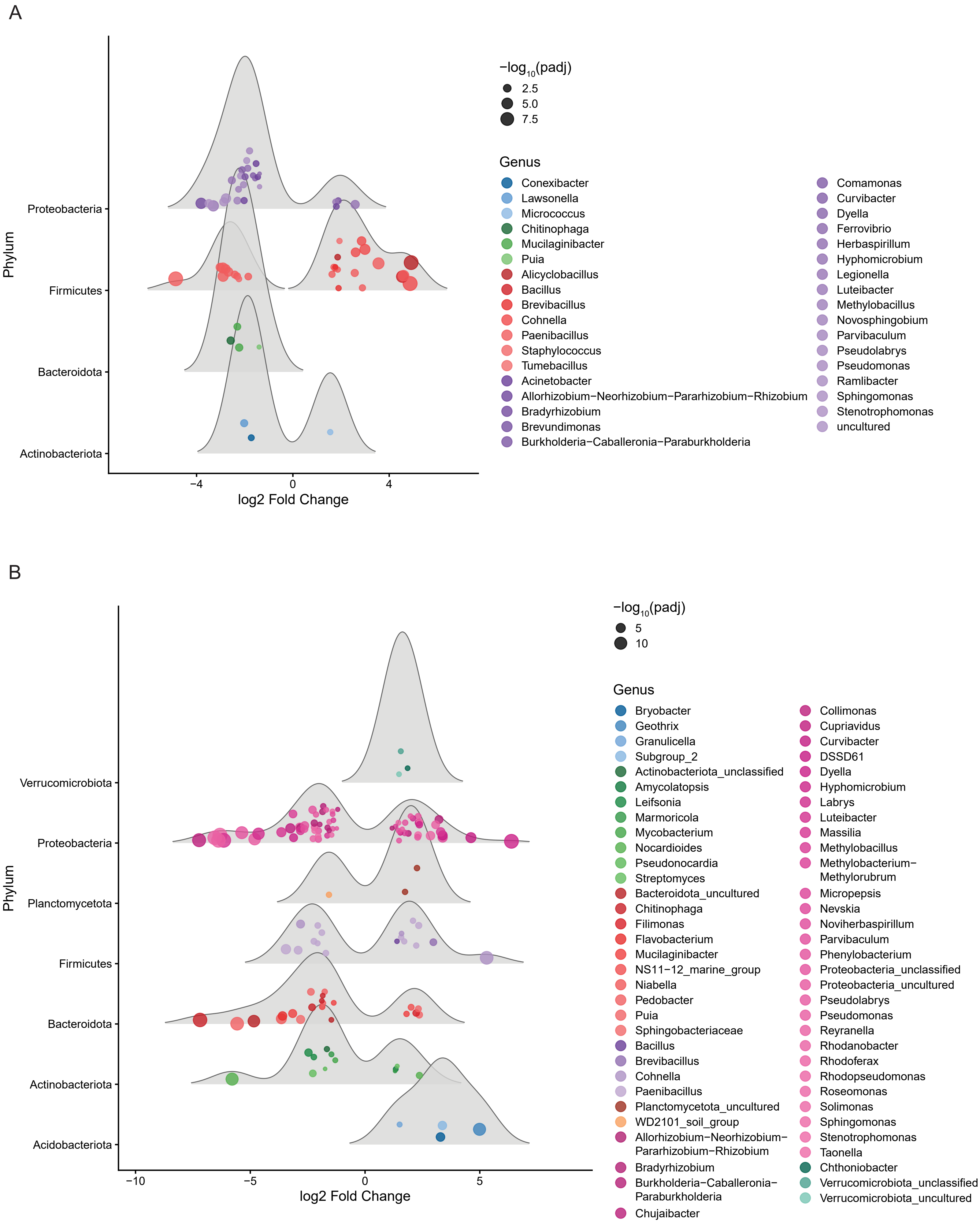
