## Supplementary figures and images for "Emergent plant-microbiome interactions impact plant health at elevated temperature"

### SuppFigure7

#### Supp. Figure 7. Endophytic 23ºC network characteristics.

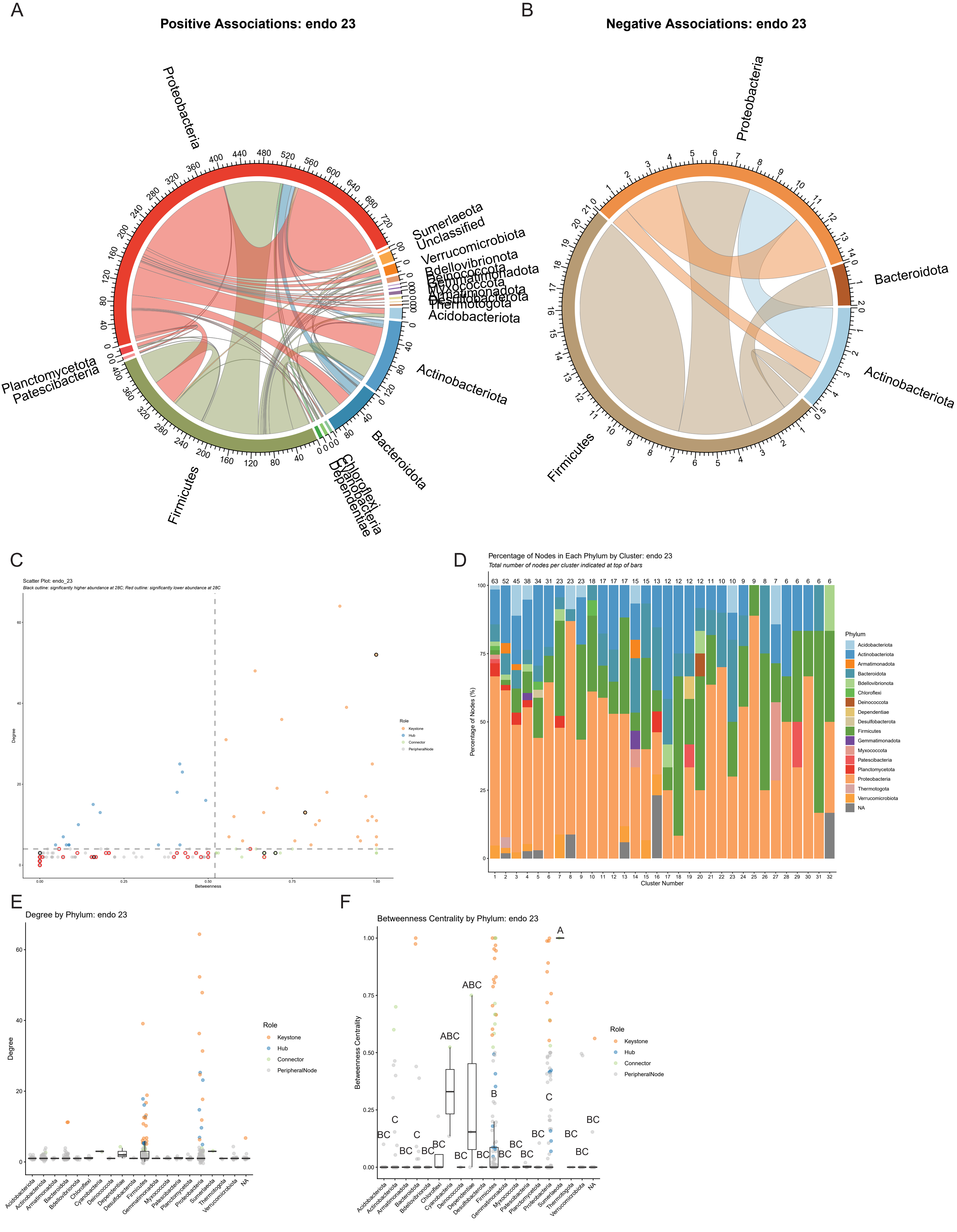

### SuppFigure8

#### Supp. Figure 8. Endophytic 28ºC network characteristics.

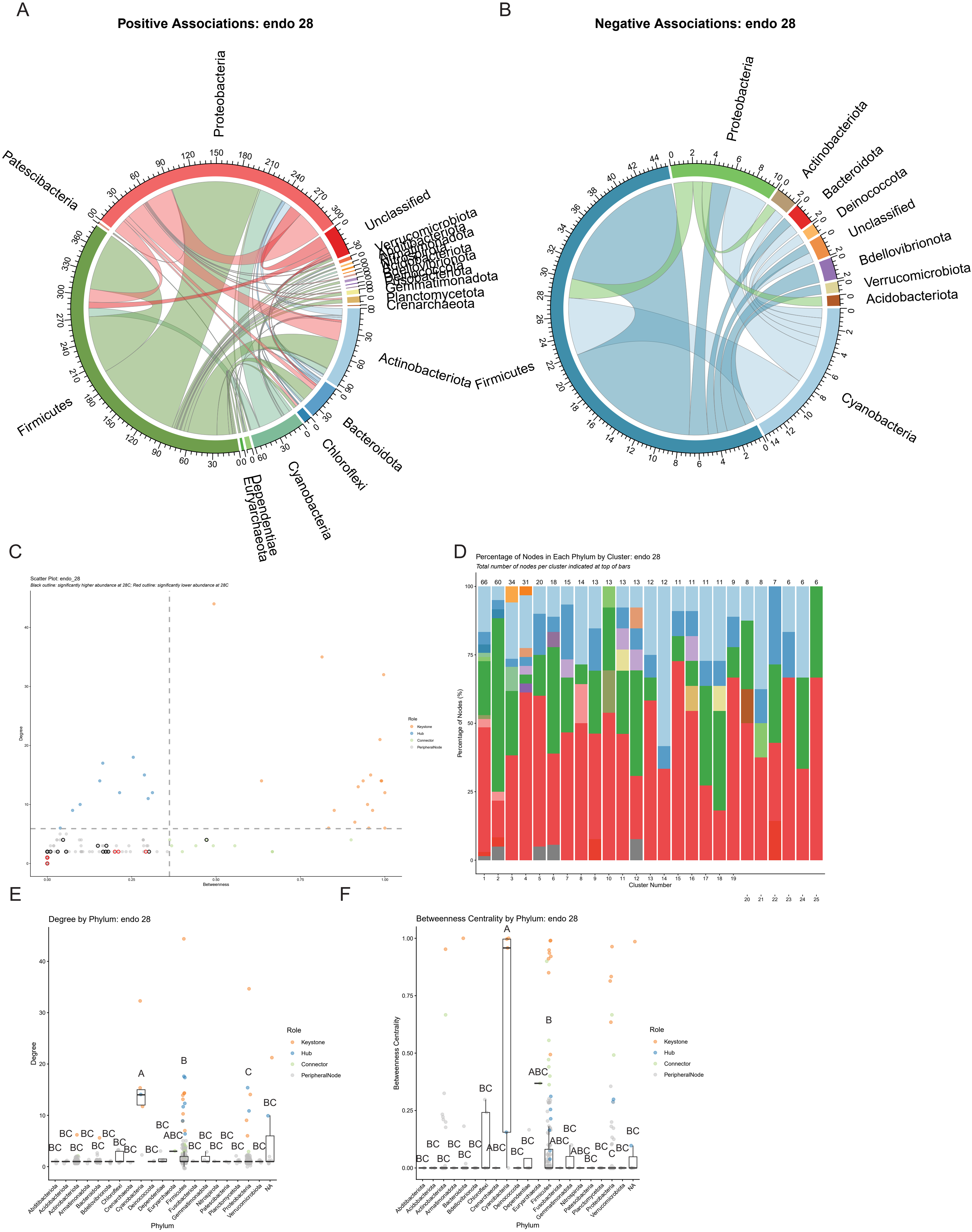

### SuppFigure9

#### Supp. Figure 9. Total 23ºC network characteristics.

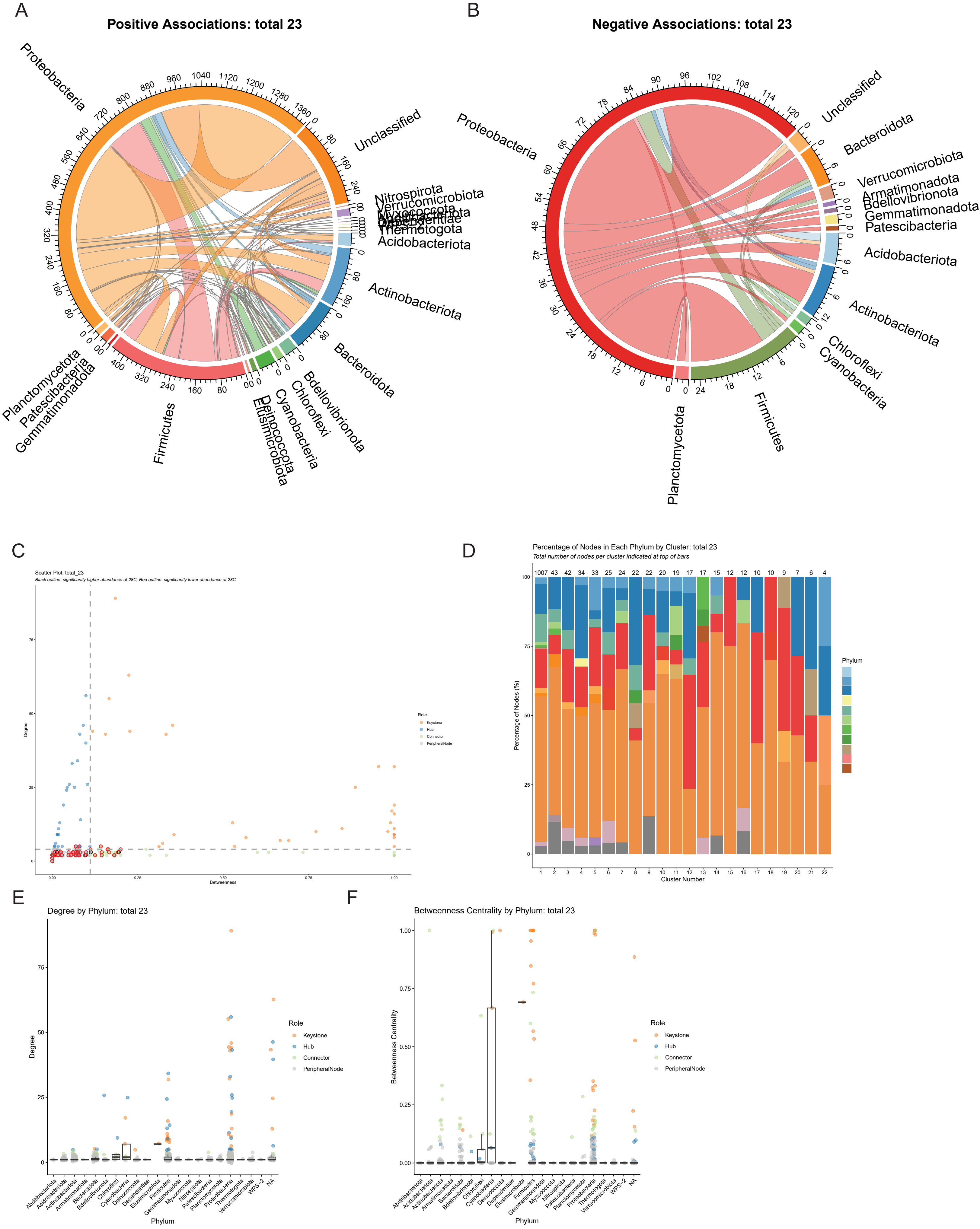

### SuppFigure10

#### Supp. Figure 10. Total 28ºC network characteristics.

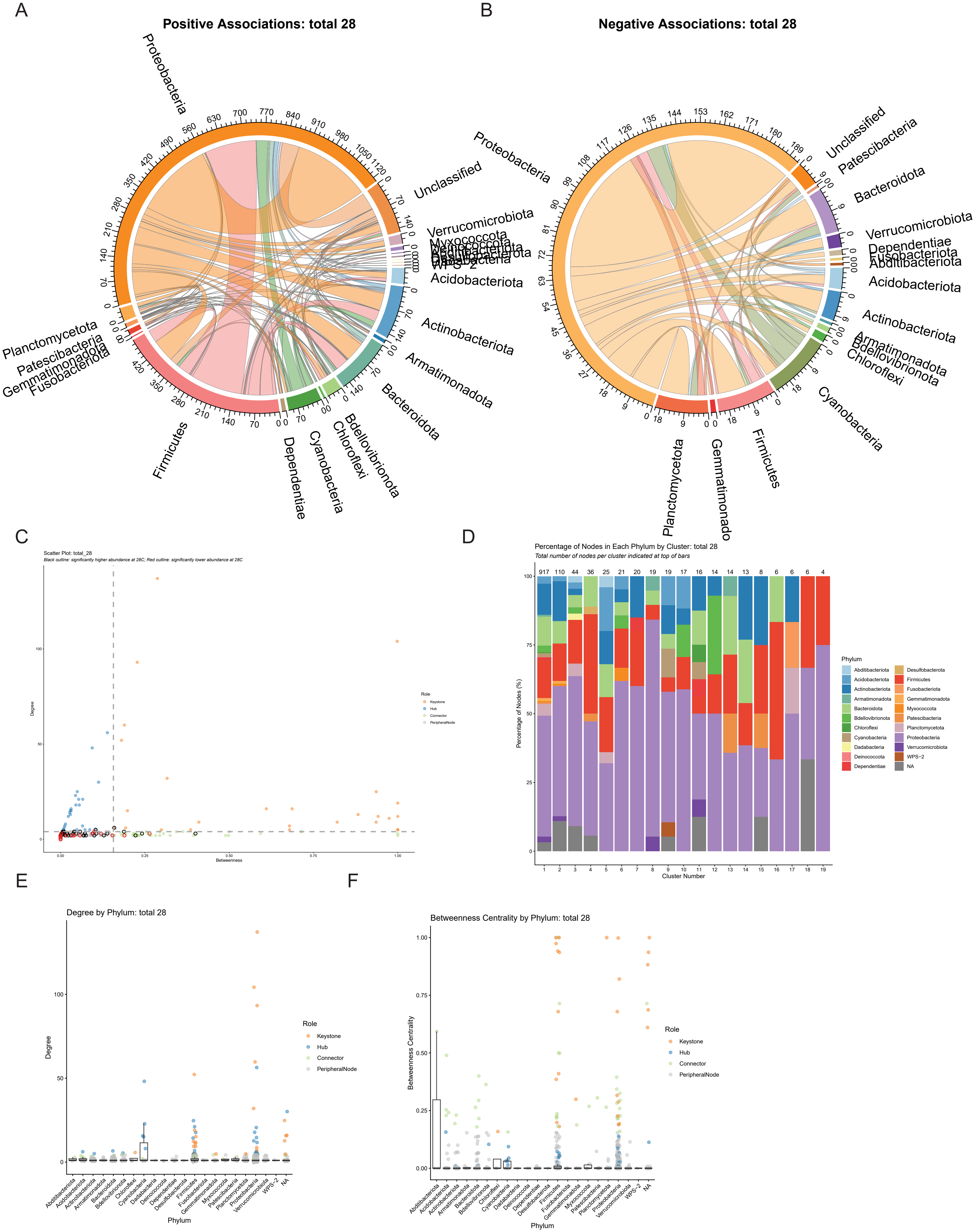

### SuppFigure11

#### Supp. Figure 11. Endophytic 23ºC vs 28ºC network comparison.

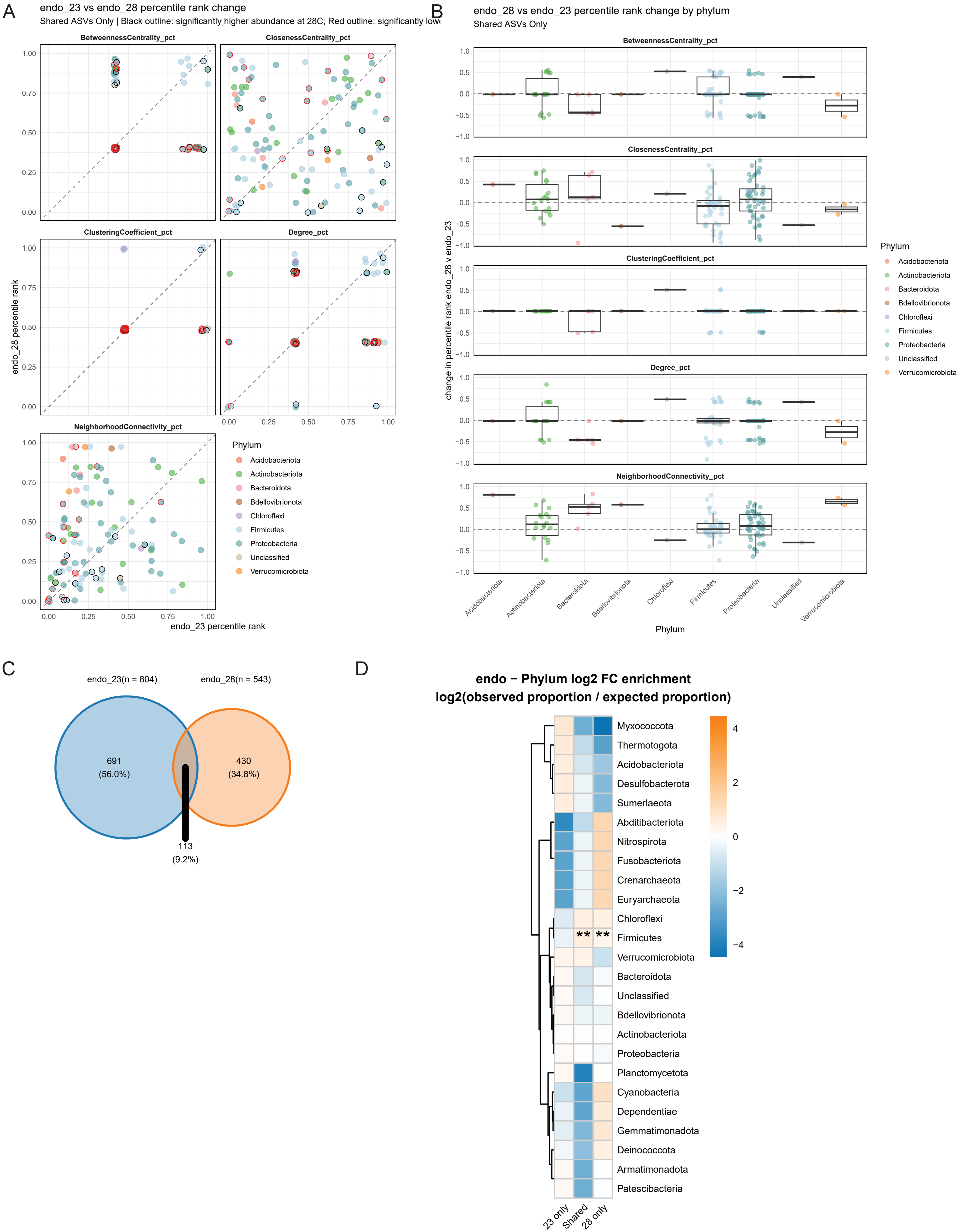

### SuppFigure12

#### Supp. Figure 12. Total 23ºC vs 28ºC network comparison.

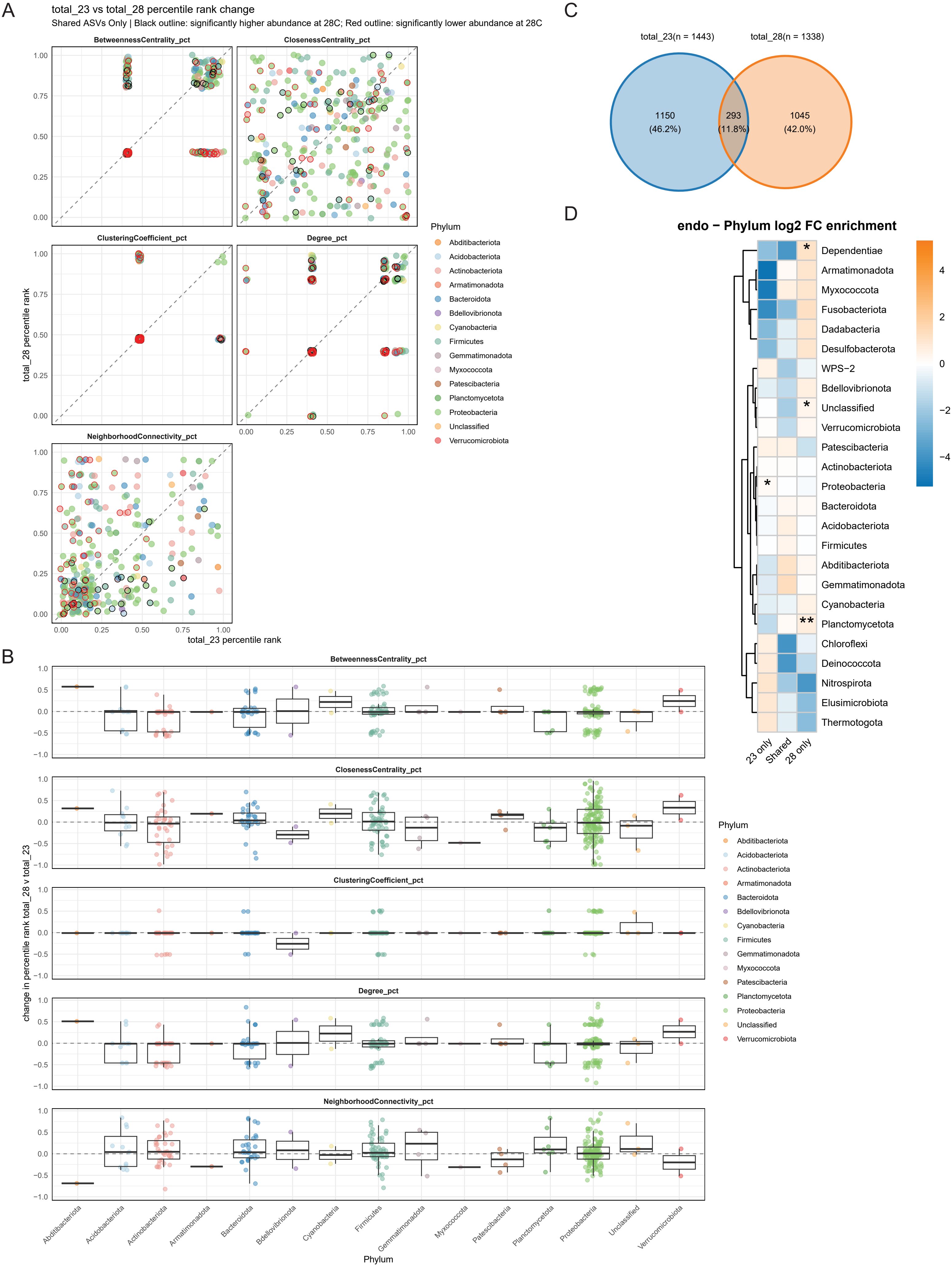

### SuppFigure13

#### Supp. Figure 13. Compare all networks

A

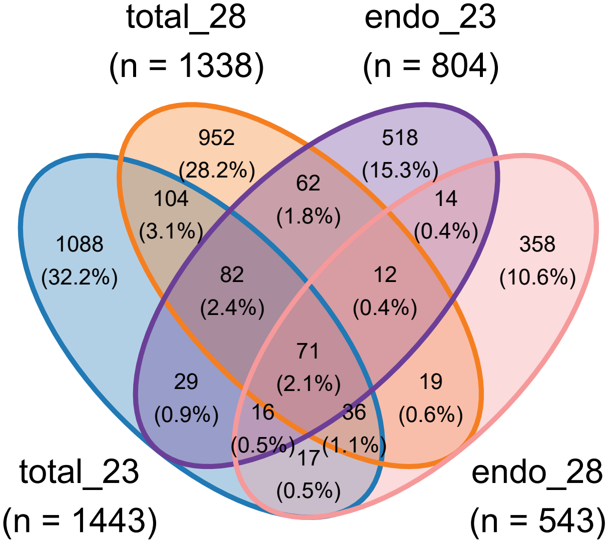
