## Supplementary material for "Emergent plant-microbiome interactions impact plant health at elevated temperature": SuppFigure15

### Supp. Figure 15. Clusters of orthologous genes associated with cuticle degrading and growth promoting strains.

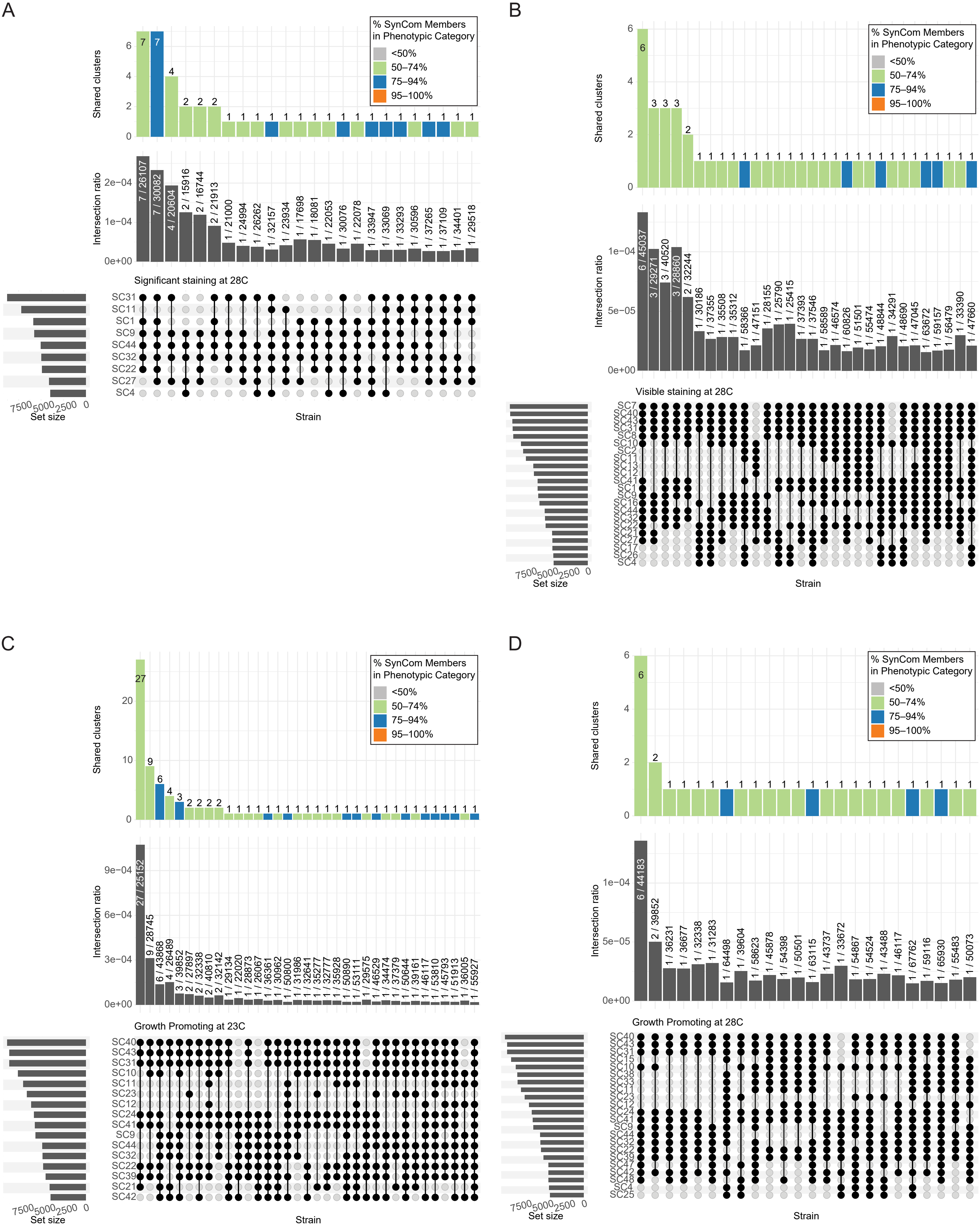
