## Supplementary material for "Emergent plant-microbiome interactions impact plant health at elevated temperature": SuppFigure16

### Supp. Figure 16. Clusters of orthologous genes unique to cuticle degrading and growth promoting strains.

A

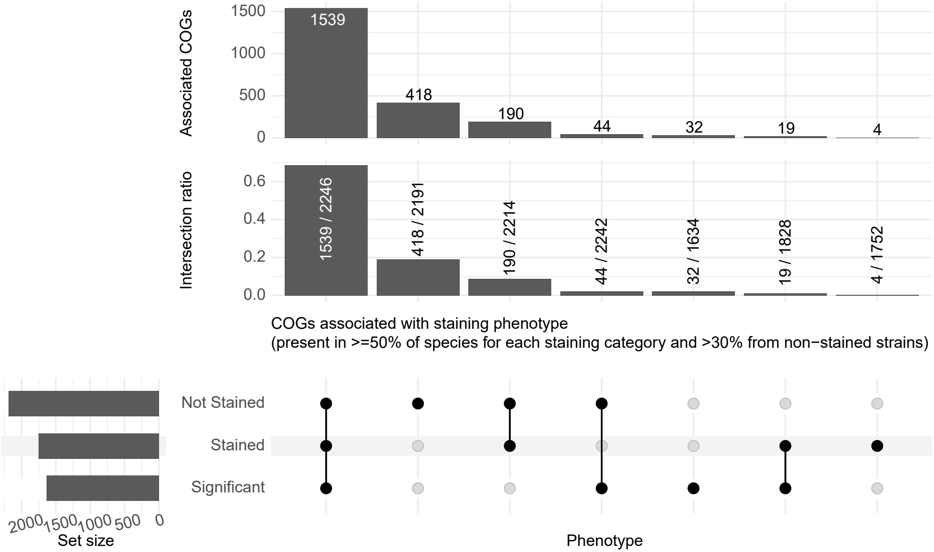



B

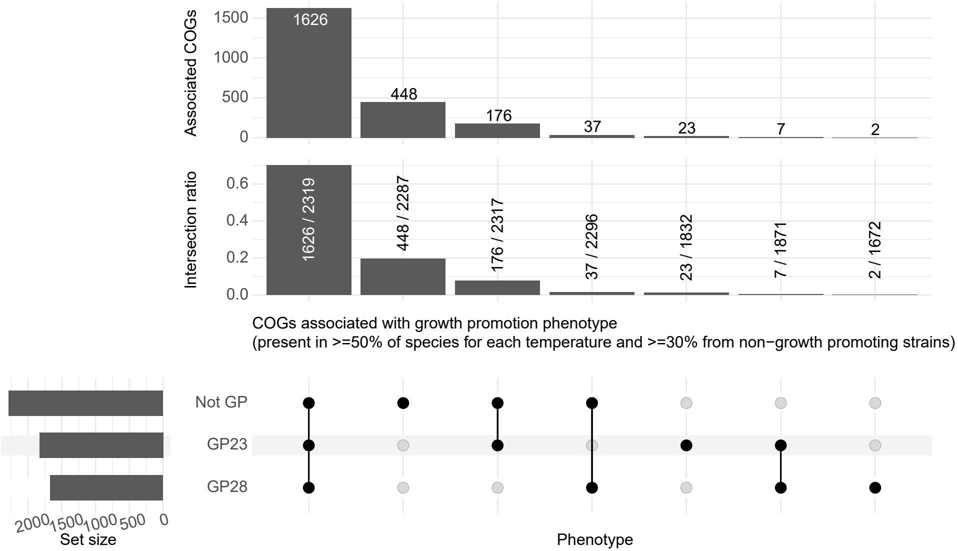
